# Cyclin D1-driven transcriptional and chromatin remodeling defines a high-risk subgroup of t(11;14) multiple myeloma

**DOI:** 10.64898/2026.12.22.776138

**Authors:** Huihuang Yan, Aneta Mikulasova, Suganti Shivaram, Stacey Lehman, David E. Mery, Hongwei Tang, Samuel Notch, Hans Anderson, Mrityunjay Joshi, Michael D Howe, Yogesh Chawla, Tianna M. Espe, Ya Li, Rong Zheng, Abhay Prasad, Yang Xu, Joel-Sean Hsu, Kiran K. Mangalaparthi, Hong Yaness, Joachim Petit, Kelli Gyotoku, Shulan Tian, Cinthya Zepeda Mendoza, Rafael Fonseca, P. Leif Bergsagel, Esteban Braggio, Vincent Rajkumar, Shaji Kumar, Mala Shanmugam, Daniel Rico, Richard K. Kandasamy, Akhilesh Pandey, Hao Yan, Wilson Gonsalves, Fenghuang Zhan, Taro Hitosugi, Brian A. Walker, Linda B. Baughn

## Abstract

**Background:** Cyclin D1, encoded by *CCND1*, is highly expressed in ∼15-20% of multiple myeloma (MM) patients due to the chromosomal translocation t(11;14)(q13;q32). Although known for its role in cell-cycle regulation, cyclin D1 also regulates transcription. However, its role in transcriptional and epigenomic dysregulation in MM remains underexplored.

**Methods:** We integrated RNA-sequencing data from two MM patient cohorts (CoMMpass and Mayo Clinic) with multiomic profiling of wild-type (WT) and cyclin D1 knockout (KO) U266B1 cells and MM patient-derived xenografts.

**Results:** Cyclin D1 loss in U266B1 is associated with changes in histone marks and/or chromatin accessibility, predominantly at distal regulatory regions. Of the gene differentially expressed between WT and KO cells, 43 showed concordant changes in patient cohorts, including *ASS1*, which encodes the rate-limiting enzyme of arginine synthesis. ATAC-sequencing footprinting suggested higher ATF4 occupancy in WT cells. An accessible *ASS1* enhancer contained an ATF4 motif and showed greater H3K27ac enrichment and ATF4 binding in WT than in KO cells, as demonstrated by ChIP-seq and CUT&RUN, respectively. Cyclin D1 re-expression restored *ASS1* levels while ATF4 knockdown reduced *ASS1* expression. Cyclin D1 KO cells had reduced *ASS1* expression, lower intracellular arginine levels and impaired growth. Within t(11;14) MM, the CD1 molecular subtype showed higher *ASS1* expression than CD2 (P < 0.001), accompanied by a more active chromatin state at the *ASS1* promoter in patient-derived xenografts. Higher *ASS1* expression was associated with poorer survival, including after multivariable adjustment in t(11;14) CoMMpass patients (HR per TPM, 1.07, *P =* 0.042). ASS1 protein levels were higher in plasma cell leukemia than in MM (P < 0.001).

**Conclusions:** Our findings reveal a non-canonical role of cyclin D1 in chromatin remodeling and transcriptional regulation of *ASS1*, linking cyclin D1 to altered arginine metabolism. Increased *ASS1* expression defines a subgroup of t(11;14) MM with poor prognosis.

**Key Points:**

1. Cyclin D1 upregulates *ASS1* via ATF4 binding and enhancer activation, with high *ASS1* expression linked to poor survival in t(11;14) MM
2. Cyclin D1 loss lowers ASS1 and intracellular arginine levels and impairs MM cell growth

**Scientific category:** Data Sharing Statement: All raw ChIP-seq, ATAC-seq and RNA-seq data generated in U266B1 WT and KO samples will be available in the Gene Expression Omnibus. Mayo raw RNA-seq counts are available as supplementary data.

## INTRODUCTION

Cyclin D1, encoded by *CCND1*, is a critical regulator of cell cycle progression, mediating the G1/S phase transition through CDK4/6 phosphorylation of retinoblastoma protein (RB) ^1^. In the plasma cell (PC) malignancy, multiple myeloma (MM), cyclin D1 is overexpressed at high levels in ∼15-20% of cases through the chromosomal translocation t(11;14)(q13;q32), which juxtaposes *CCND1* to the *IGH* super-enhancer regions, although it can also be expressed at lower levels in other cytogenetic subgroups ^2^.

Although cyclin D1 has a well-established role in cell cycle regulation, the generally low proliferative state of MM cells ^3,4^ suggests that cyclin D1 may have non-canonical functions, including transcriptional regulation independent of CDK4/6 kinase activity with both activating and repressive functions ^5,6^. In breast cancer, cyclin D1 has been shown to bind and activate the estrogen receptor ^7^, while in prostate cancer, cyclin D1 binds and represses the androgen receptor ^8^. Mechanistically, cyclin D1 appears to regulate gene expression in part by regulating local chromatin state ^9,10^. In mantle cell lymphoma (MCL), another malignancy characterized by t(11;14), cyclin D1 has been shown to cause global transcriptional changes which were associated with clinical outcomes ^11,12^. Cyclin D1 occupancy was found at promoters of cyclin-D1-regulated genes, which were associated with increased chromatin accessibility and changes in gene expression ^11,12^.

However, the function of cyclin D1 in gene regulation in the t(11;14) MM subtype remains undefined ^13^. Here, we investigated the global transcriptional and epigenomic consequences of altered cyclin D1 expression in MM. We characterized a cyclin D1 gene signature and revealed a role for cyclin D1 in chromatin-mediated gene regulation, including modulating *ASS1* and arginine metabolism, that may render some t(11;14) cases independent of external arginine when citrulline is available for their cell growth.

## METHODS

### Multiple myeloma patient cohorts

Four independent primary MM cohorts were utilized: 1) the publicly available Relating Clinical Outcomes in the CoMMpass cohort (NCT01454297), 2) a Mayo Clinic cohort previously described in ^14^, 3) MM patient-derived xenografts (PDXs) and 4) the University of Arkansas for Medical Sciences (UAMS) validation cohort. The CoMMpass study was approved by ethics committees or institutional review boards (IRB) at individual sites and by the IRB at Mayo Clinic and UAMS. All patient samples were collected with written informed consent and the research involving human material and human data was performed in accordance with the Declaration of Helsinki. Clinical, demographic, and RNA sequencing (RNA-seq) data from 697 patients in the CoMMpass cohort and 661 patients in the Mayo Clinic cohort were utilized and MM cytogenetic abnormalities were called using whole genome sequencing (WGS) in the CoMMpass cohort and by fluorescence in situ hybridization (FISH) in the UAMS cohort and in the Mayo Clinic cohort as previously described in Tang, et al. ^14^. Clinical, demographic, and Affymetrix Human Genome U133 Plus 2.0 microarray (Affymetrix, now Thermo Fisher Scientific, Waltham, MA) data from 2,526 patients in the UAMS validation cohort were utilized. Sample numbers for each analysis are provided in the figure legends.

Generation of MM PDXs ^15^, and PDX sample cleavage under targets and tagmentation (CUT&Tag) analysis, RNA-seq library preparation and sequencing and Affymetrix gene expression profiling and data analysis is described in **Supplementary Methods**. PDX tumors were collected for downstream analysis at the humane endpoint or when tumor-burden criteria were reached. All animal procedures were approved by the Indiana University School of Medicine Institutional Animal Care and Use Committee.

### Additional human cohorts

We utilized previously published RNA-seq data as healthy B-cell lineage controls for gene expression during plasma cell differentiation ^16^. Chromatin state data generated using the ChromHMM 18-state model ^17^ from the EpiATLAS dataset were obtained from the International Human Epigenome Consortium (IHEC) ^18^.

### Human myeloma cell lines (HMCLs)

Two clones of cyclin D1 knockout (KO) were engineered in U266B1 human myeloma cell line (HMCL) by Synthego (Redwood City, CA) (**Figure 1**, **Supplementary Figure 1A**). Cell line drug treatment assays were performed as described in ^19^. Acquisition and culture of U266B1, KMS12BM and KMS12PE, knockout generation and all assay methodology including cell cycle analysis, proteomics, chromatin immunoprecipitation sequencing (ChIP-seq), assay for transposase-accessible chromatin with high-throughput sequencing (ATAC-seq), DNA-templated spatially controlled proteolysis targeting chimeras (DTAC) evaluations, western blotting, metabolomics, flow cytometry, lentiviral cyclin D1 overexpression and short interfering RNA (siRNA) are described in detail in **Supplementary Methods,** with the *CCND1* open reading frame, primer sets, qPCR assay IDs and siRNAs in **Supplementary Tables 1A-C.**

**Figure 1.**
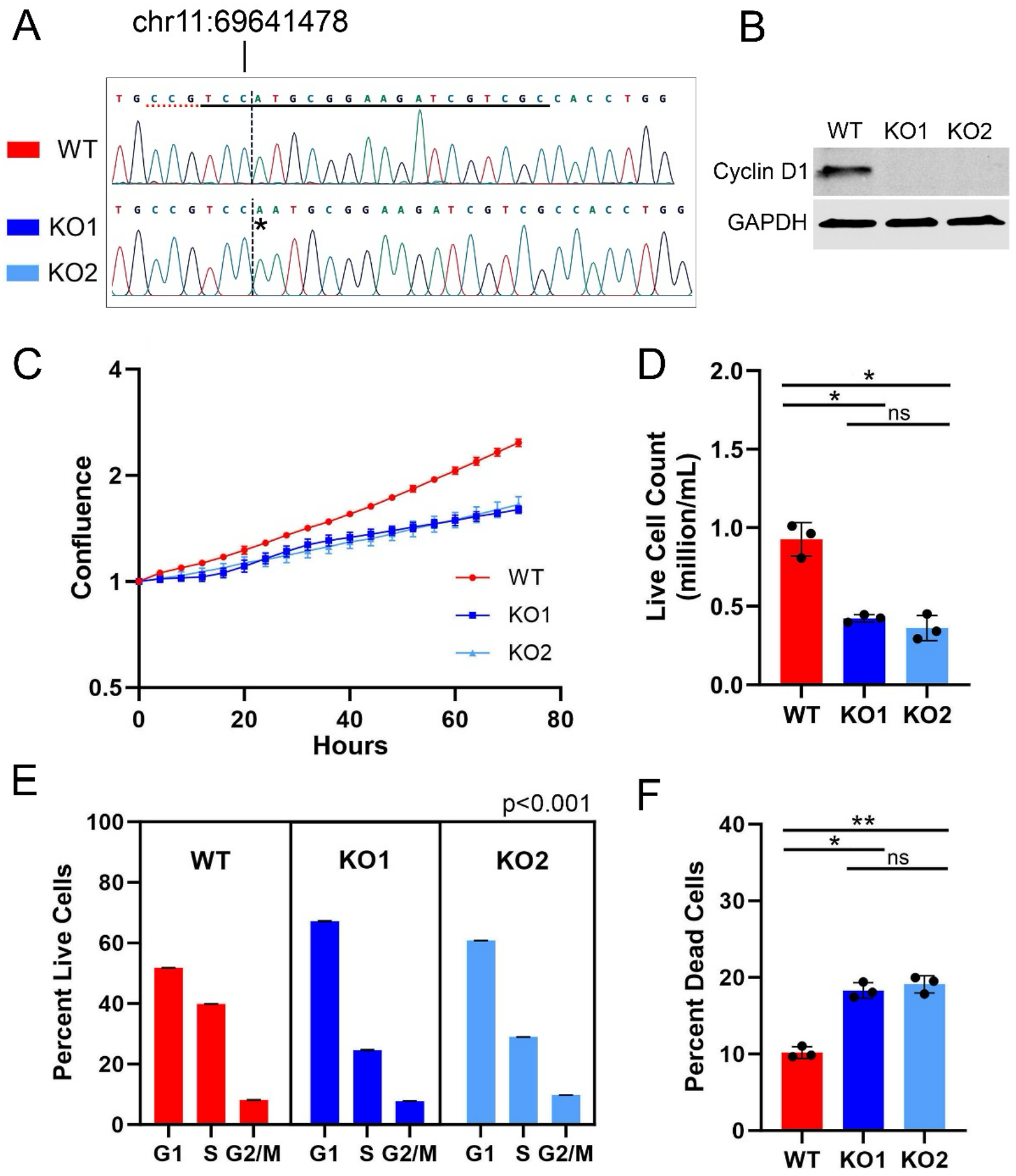
Generation of cyclin D1 knockout cell lines. **A.** Sanger sequencing showing the wild type (WT) and edited sequences in the region around the guide sequence in U266B1. The horizontal black underlined region represents the guide sequence. The horizontal red dashed underline is the Protospacer Adjacent Motif (PAM) site. The vertical black dotted line is the actual cut site. **B.** Western blot analysis to detect levels of cyclin D1 and GAPDH in U266B1 WT cells and two clones of U266B1 cyclin D1 KO cells. **C.** IncuCyte data over 72 hours. Each point represents the mean of six technical replicates; error bars indicate standard deviation. Y-axis is at log_2_ scale. **D.** Comparison of live cell counts (millions/mL) between U266B1 WT, U266B1 KO1, and U266B1 KO2 cells after 3 days of cell culture. Cells were seeded at 0.3 million/mL, grown in regular media and counted at the end of the experiment. Each point represents the mean of three technical replicates; error bars indicate standard deviation. Statistical significance is based on a two-tailed paired Student’s t-test, shown as ****p < 0.0001, ***p < 0.001, **p < 0.01, *p < 0.05, or non-significant (ns, p ≥ 0.05). **E**. Cell cycle analysis. 5-Ethynyl-2′-deoxyuridine (EdU) Flow was performed on day 4, seeded at 0.3 million/mL. Each point represents the mean of three technical replicates; error bars indicate standard deviation. In comparison to WT, KO1 and KO2 showed significant changes in G1, S, and G2/M (overall p < 0.001). **F.** Comparison of percent dead cells as measured by annexin V/propidium iodide (PI) between U266B1 WT, KO1, and KO2 cells after 3 days of cell culture. Statistical significance is based on a two-tailed paired Student’s t-test, shown as ****p<0.0001, ***p<0.001, **p<0.01, *p<0.05), or non-significant (ns, p ≥ 0.05).

## RESULTS

### Construction of cyclin D1 knockout HMCL

To identify genes associated with changes in cyclin D1 expression, we generated a cyclin D1 knockout (KO) model in the t(11;14) HMCL, U266B1, using CRISPR/Cas9. A homozygous single base pair insertion (“A”) was introduced in exon 1 at chr11:69,641,478 (hg38) (**Figure 1A**), resulting in a frameshift and premature stop codon in exon 2, leading to complete loss of cyclin D1 protein (**Figure 1B, Supplementary Table 1D**). Two cyclin D1 KO clones were generated in U266B1, consistent with RB pathway inactivation in this line ^20^ and reduced dependence of RB-deficient cells on D-type cyclins for cell cycle progression ^21,22^. In line with these observations, the RB-null U266B1 line is resistant to the CDK4/6 kinase inhibitor palbociclib (**Supplementary Figure 1C, D**).

Compared to the wild type (WT) control, cyclin D1 KOs had reduced proliferation (**Figure 1C-E**) and increased cell death (**Figure 1F**), suggesting that cyclin D1 may promote cell growth and survival through RB-independent pathways.

### High *CCND1* expression is associated with global changes of gene expression

To define transcriptional programs associated with cyclin D1 expression, we utilized RNA-seq data from the U266B1 WT and KO cell lines, along with tumor RNA-seq data from two independent cohorts of MM (CoMMpass and Mayo Clinic) (**Figure 2A**). In the cohorts, we stratified samples into a “*CCND1*-high” group (transcripts per million [TPM] ≥ 300, all t(11;14) cases) and a “*CCND1*-low” group (TPM < 30, all hyperdiploid (HRD) cases) (**Figure 2A, B**). All t(11;14) cases in CoMMpass (N=135) and 97.8% in the Mayo Clinic cohort (N=136) were classified as *CCND1*-high. Differential expression (DE) analysis of “*CCND1*-high” vs. “*CCND1*-low” identified 2,385 and 2,732 genes in CoMMpass and Mayo Clinic cohorts, respectively (**Supplementary Table 2**) with 1,096 genes showing concordant changes across cohorts. Only one-third (N=368) of concordant genes were upregulated in the *CCND1*-high group (**Figure 2C)**, indicating an overall downregulation of gene expression in association with high *CCND1* expression. A similar pattern was reported in MCL, where *CCND1* overexpression contributed to global transcriptional downregulation ^11^.

**Figure 2.**
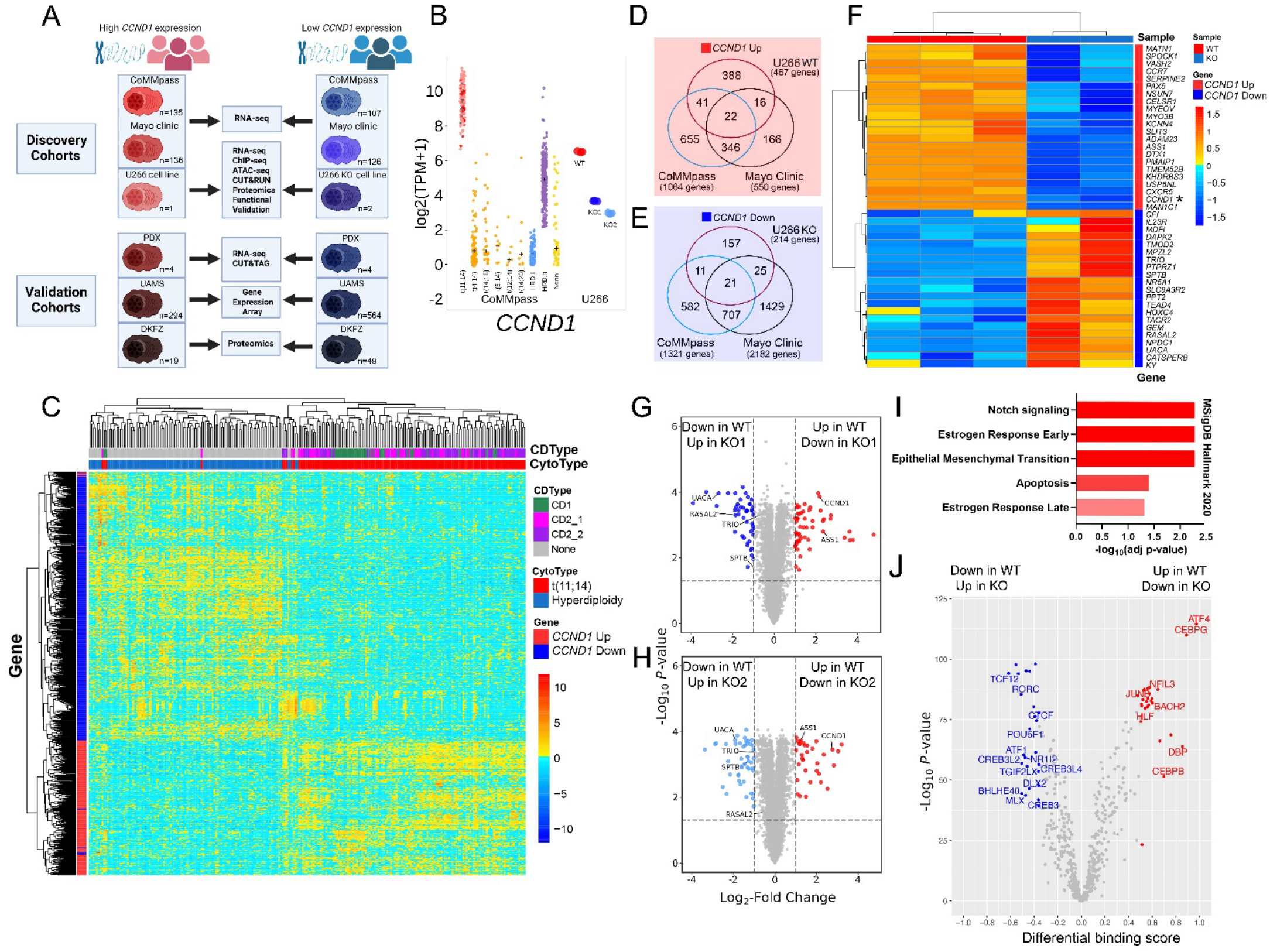
Differential gene expression in association with cyclin D1. **A.** Study design schematic. Gene expression was compared between *CCND1*-high and *CCND1*-low MM samples in two independent patient cohorts (CoMMpass and Mayo Clinic) and between U266B1 WT and *CCND1* KO cells in the discovery cohort. The validation cohorts included the PDX models, UAMS and German Cancer Consortium (DKTK). Figure was generated using BioRender. **B.** Dot plot of *CCND1* expression levels in the CoMMpass baseline cases (left), grouped by cytogenetic subgroup, and in U266B1 WT and cyclin D1 KO cell lines (right). TPM: transcripts-per-million; Other, cytogenetic abnormality undefined. HRD.L represents hyperdiploid cases with low *CCND1* expression and HRD.H represents hyperdiploid cases with high *CCND1* expression. **C**: Heatmap showing expression changes of differentially expressed genes shared between CoMMpass and Mayo cohorts. Only the 368 upregulated and 728 downregulated genes identified in the t(11;14) group (*CCND1*-high, TPM ≥300) vs. hyperdiploidy group (*CCND1*-low, TPM <30) in both cohorts are shown. The plot took the log_2_TPM expression values as input. For the t(11;14) group, the expression signature groups CD1 and CD2 were shown. **D.** Overlap of genes upregulated in U266B1 WT vs. cyclin D1 KO and those upregulated in *CCND1*-high vs. *CCND1*-low in the patient cohorts. **E.** Overlap of genes downregulated in U266B1 WT and those downregulated in *CCND1*-high in the patient cohorts. **F.** Heatmap showing expression changes of shared differentially expressed genes. Only the 43 genes that are upregulated (n=22) or downregulated (n=21) in the U266B1 WT vs. cyclin D1 KO with concordant expression changes (i.e., upregulated or downregulated in the t(11;14) *CCND1*-high group) in both patient cohorts were displayed. **G**–**H**. Differences in the abundance of proteins between WT and KO1 in **G** and between WT and KO2 in **H** as measured by proteomic analysis. Genes with significant changes are highlighted. **I.** Enriched pathways associated with the 22 shared upregulated genes shown in D. MsigDB, Human Molecular Signatures Database. **J.** Volcano plot highlighting TFs with significant changes of footprints between WT and cyclin D1 KO in U266B1. TFs with increased and decreased footprint scores in WT relative to KO were shown in red and blue text, respectively. Only a subset of significant TFs was shown with names. TF, transcription factor; TPM, transcripts-per-million.

DE analysis revealed 467 genes with increased expression and 214 genes with decreased expression in U266B1 WT versus KO (**Supplementary Table 3**). Of these, 43 genes (22 WT-up and 21 WT-down) showed concordant expression changes between *CCND1*-high and *CCND1*-low groups across both patient cohorts (**Figure 2D, E**), representing cyclin D1-associated genes conserved across the cell line model and primary patient cohorts and independent of RB-mediated cell cycle-responsive genes (**Figure 2F**). Among the 22 WT-up genes, there were several with established roles in MM biology unique to t(11;14), including *ASS1*, *PAX5* and *PMAIP1*. Proteomic analysis confirmed differential expression for some of these genes, including ASS1 (**Figure 2G, H, Supplementary Figure 1B, Supplementary Table 4**).

We performed pathway enrichment analysis using the Human Molecular Signatures Database Hallmark gene set. Among the 22 genes upregulated in both U266B1 WT and *CCND1*-high groups, enrichment of pathways relevant to MM biology (**Figure 2I**), including NOTCH signaling, estrogen response early, epithelial mesenchymal transition and apoptosis were identified (all with *P* < 0.05).

### Cyclin D1 is linked to chromatin changes in U266B1

We performed ATAC-seq and ChIP-seq of three active marks (H3K4me3, H3K4me1 and H3K27ac) in U266B1 WT and KO lines identifying 69,072 consensus ATAC-seq peaks and 37,907–74,797 peaks across the histone marks (**Table 1**).

**Table 1.** Summary of differential gene expression and chromatin analyses between cyclin D1 KO and WT in U266B1. For RNA-seq, expressed protein-coding genes from chr1-22 and chrX with minimal expression level of TPM ≥0.1 in at least one of the samples were included in the analysis. For chromatin marks, peaks from chr1-22 and chrX and present in at least two of the samples were included in the analysis. Differential genes and peaks were identified by edgeR, at the cutoff of FDR <0.05 and absolute fold-change ≥2 (genes) or ≥1.5 (peaks). Differential peaks were split into those in the proximal (TSS ± 2 kb) and others in the distal (> 2 kb away from TSS) regions of expressed protein-coding genes. Shown are the number of genes and peaks, with percentage in parentheses. KO, cyclin D1 knockout; WT, wild type; TSS, transcription start site.

| Dataset | WT up | WT down | WT up + down | No change | Total |
|---|---|---|---|---|---|
| RNA-seq | 467 (3.14%) | 214 (1.44%) | 681 (4.58%) | 14196 (95.42%) | 14877 |
| ATAC-seq | 233 (0.34%) | 547 (0.79%) | 780 (1.13%) | 68292 (98.87%) | 69072 |
| Proximal | 13 (1.67%) | 13 (1.67%) | 26 (3.33%) |  |  |
| Distal | 220 (28.21%) | 534 (68.46%) | 754 (96.67%) |  |  |
| H3K27ac | 805 (1.76%) | 591 (1.29%) | 1396 (3.04%) | 44457 (96.96%) | 45853 |
| Proximal | 51 (3.65%) | 78 (5.59%) | 129 (9.24%) |  |  |
| Distal | 754 (54.01%) | 513 (36.75%) | 1267 (90.76%) |  |  |
| H3K4me1 | 659 (0.88%) | 1346 (1.80%) | 2005 (2.68%) | 72792 (97.32%) | 74797 |
| Proximal | 30 (1.50%) | 28 (1.40%) | 58 (2.89%) |  |  |
| Distal | 629 (31.37%) | 1318 (65.74%) | 1947 (97.11%) |  |  |
| H3K4me3 | 170 (0.45%) | 201 (0.53%) | 371 (0.98%) | 37536 (99.02%) | 37907 |
| Proximal | 28 (7.55%) | 18 (4.85%) | 46 (12.40%) |  |  |
| Distal | 142 (38.27%) | 183 (49.33%) | 325 (87.60%) |  |  |

Differential analysis followed by k-means clustering identified genes (**Supplementary Figure 2A, Supplementary Table 3)** and peaks (**Supplementary Figures 2B-E, Supplementary Table 5**) with significant and directionally consistent changes across replicates. For ATAC-seq and H3K4me3 ChIP-seq, only ∼1% of peaks showed differential accessibility and occupancy, respectively, between WT and KO cells (fold-change ≥ 1.5 and false discovery rate [FDR] < 0.05; **Table 1**). In contrast, enhancer-associated marks showed more extensive changes, affecting 3% of H3K27ac peaks and 2.7% of H3K4me1 peaks (**Table 1, Supplementary Figures 2C, E**). While there was a preferential reduction in signal in WT cells in ATAC-seq and H3K4me1, there was an opposite trend for H3K27ac, indicating a relative gain of active enhancers associated with cyclin D1 expression. H3K4me3 did not show a strong directional skew. Most differential peaks were located distal to transcriptional start sites (> 2 kb) for ATAC-seq (96.7%), enhancer marks (H3K27ac 90.8% and H3K4me1 97.1%), and promoter mark H3K4me3 (87.6%) (**Supplementary Figure 2F**).

### Cyclin D1-linked chromatin alterations are enriched in regulatory regions of differentially expressed genes in U266B1

To evaluate whether cyclin D1-associated chromatin alterations were linked to gene expression changes, we mapped differential peaks to promoter regions of expressed genes. Concordant expression changes were associated with 42.3% of differential ATAC-seq peaks, 64.0% of H3K4me3, 24.7% of H3K27ac, and 18.1% of H3K4me1 peaks (**Supplementary Figure 2G**). H3K4me3 exhibited the strongest association with transcriptional changes and discordance changes were rare (one H3K4me3 and four H3K4me1).

We repeated the analysis with non-differential peaks mapped to promoter regions. Only 0.9–3.3% of peaks were associated with differentially expressed genes. Differential promoter-associated peaks showed 8.5- to 29.4-fold enrichment for association with differentially expressed genes compared to non-differential peaks (chi-square test *P =* 6.34×10^-179^ to 8.94×10^-20^; **Supplementary Figure 2G**) indicating that cyclin D1-associated chromatin alterations at proximal regulatory regions are coupled with gene expression changes following cyclin D1 knockout.

For distal peaks, target genes were assigned using publicly available Hi-C and H3K27ac HiChIP data from GM12878. Using HiChIP data, comparison to non-differential peaks, differential peaks showed 2.0- to 3.7-fold enrichment for association with gene expression changes (*P* = 5.08×10^-111^ to 4.52×10^-6^; **Supplementary Figure 2G**). Analysis of Hi-C data revealed significant, although more modest, enrichment of differential peaks associated with gene expression changes compared to non-differential peaks (fold enrichment: 1.3–2.9; *P* = 4.29×10^-2^ to 9.32×10^-102^; **Supplementary Figure 2G**). Cyclin D1-associated chromatin alterations at both proximal and distal regulatory regions contribute to expression changes in U266B1.

### Alterations of transcription factor occupancy in regions of differential chromatin accessibility

We next asked whether cyclin D1 could affect transcription factor (TF) binding. Across the 780 differential ATAC-seq peaks between WT and KO cells **(Supplementary Figure 2B),** we calculated footprint scores for 598 TF motifs and used differences in footprint scores between WT and KO as a proxy for changes in TF occupancy.

We identified 20 and 27 motifs with increased and decreased footprint scores in the WT relative to KO (all *P* ≤ 4.30×10^-40^), respectively. Motifs with increased footprint scores were enriched for ATF4, CEBPG, DBP, CEBPB, NFIL3, ATF3, and BATF3 TFs. In contrast, motifs with decreased footprint scores included TCF3, TCF12, TCF4, SNAI3, and RORC TFs (**Figure 2J, Supplementary Table 6**).

### Cyclin D1 regulates expression of *ASS1*

Given the role of *ASS1* in metabolic reprogramming and stress response in many malignancies ^23,24^, we next explored the relationship between cyclin D1 and *ASS1 (***Figure 2F**), which encodes argininosuccinate synthetase 1, the rate-limiting enzyme in arginine synthesis.

*ASS1* expression was higher in *CCND1*-high than *CCND1*-low patient samples in both the CoMMpass (log_2_FC=1.1, FDR < 0.001) and Mayo Clinic (log_2_FC=1.17, FDR < 0.001) cohort (**Supplementary Table 2, Figure 3A)**.

**Figure 3:**
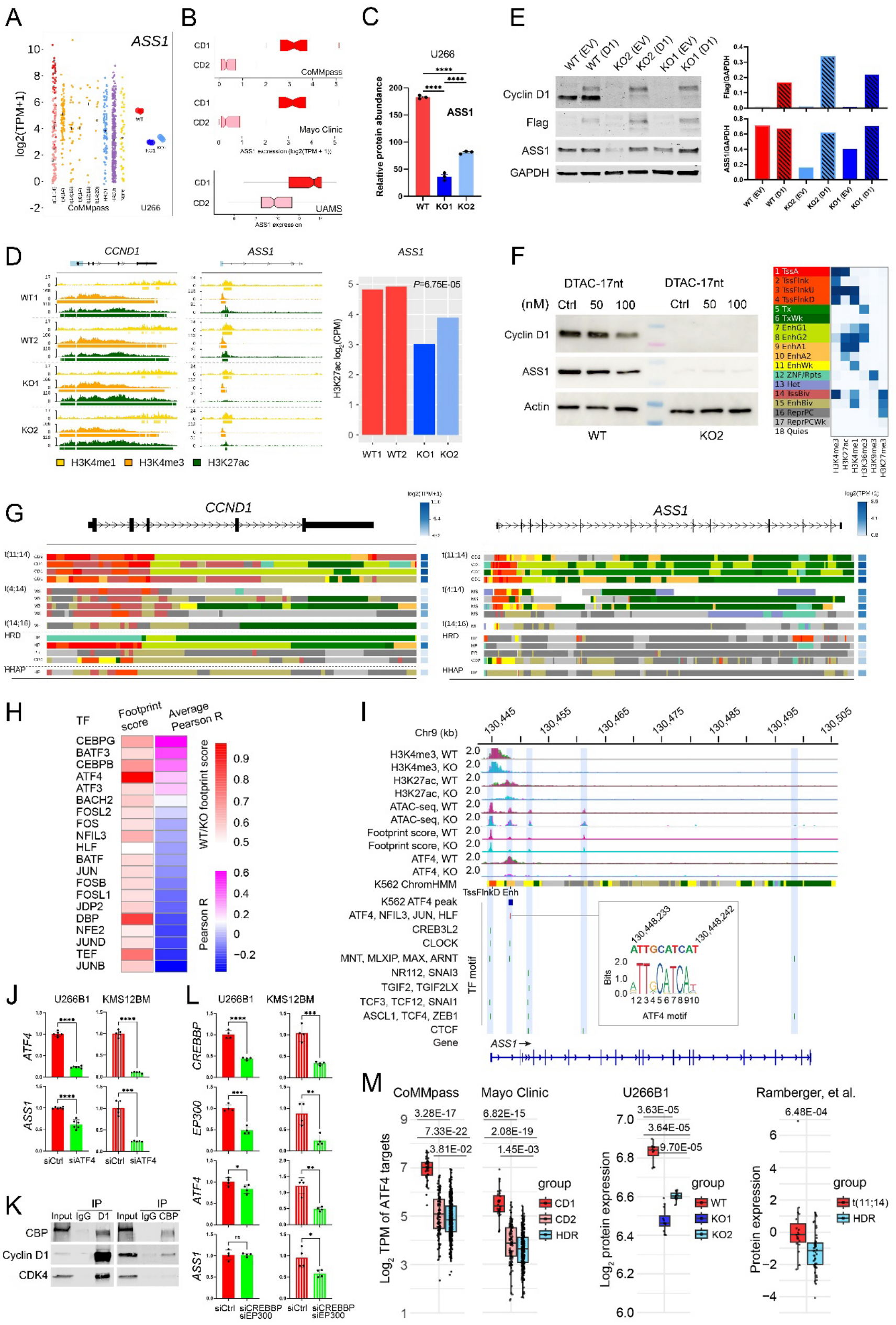
Cyclin D1 is associated with an increase in *ASS1* expression. **A.** Dot plot of *ASS1* expression levels in the CoMMpass baseline cohort (left), grouped by cytogenetic subgroups, and in U266B1 WT and KO cell lines (right). U266B1 WT had higher *ASS1* expression than KO. TPM: transcripts-per-million; Other, cytogenetic abnormality undefined. **B**. *ASS1* expression between t(11;14) CD1 and CD2 subgroups in the CoMMpass cohort and Mayo cohort. The left and right lines in the plot represent the 25^th^ and 75^th^ percentiles of *ASS1* levels (log_2_TPM), with the thicker vertical line representing the median. *ASS1* expression was compared between CD1 and CD2 molecular subgroups in pretreatment CD138-selected plasma-cell samples from patients with newly diagnosed multiple myeloma (NDMM, n = 294) in the UAMS validation cohort. Horizontal notched boxplots illustrated the distribution of *ASS1* expression in the CD1 (n = 126) compared with CD2 (n = 168). *ASS1* expression differed between CD1 and CD2 (two-sided Welch’s t-test, P < 0.001; Cohen’s d = 1.23). Expression was measured using Affymetrix probe set 207076_s_at. **C.** Differences in the abundance of ASS1 protein between U266B1 WT and two KO lines. **D.** ChIP-seq data representing occupancy of H3K4me1, H3K4me3, and H3K27ac at the *CCND1* and *ASS1* loci. Tracks show Reads Per Genomic Content (RPGC)-normalized coverage generated using 25-bp bins. Light blue shading at the gene annotation track marks the TSS ± 1 kb. Quantification of H3K27ac at the *ASS1* locus on the right. **E.** Western blot analysis (left) and quantification (right) in U266B1 WT and KO. Left: Western blot analysis to detect levels of cyclin D1, Flag, and ASS1 in U266B1 WT, U266B1 *CCND1* KO1, and U266B1 *CCND1* KO2 cells after Lentiviral infection with 3xflag-CCND1 (D1) expressing or control (empty vector, EV) lentiviral particles. Densitometry of western blotting on the right. **F.** Western blot analysis to detect levels of cyclin D1, ASS1 and Actin in U266B1 WT and U266B1 *CCND1* KO2 cells following cyclin D1 DTAC treatment. DTAC, DNA-templated spatially controlled proteolysis targeting chimeras. **G**. Chromatin-state profiles from MM PDX samples at the *CCND1* and *ASS1* loci across cytogenetic subgroups and gene expression signatures ^25^. The annotation on the right shows expression of the corresponding gene as log_2_(TPM + 1), with blue shading indicating expression level. HRD, hyperdiploid; HHAP, hyperhaploid. **H.** Heatmap showing average Pearson correlation of expression between *ASS1* and 20 TFs in two patient cohorts, alongside their U266B1 WT/KO footprint scores. These TFs showed increased footprint scores in U266B1 WT compared to KO. **I.** TF binding motifs identified at the *ASS1* locus. The first six tracks displayed normalized signals from H3K4me3 and H3K27ac ChIP-seq and ATAC-seq (counts per million). Additional tracks show U266B1 footprint scores, ATF4 CUT&RUN in U266B1 WT and KO, the *ASS1*-expressing K562 (DepMap, log2(TPM+1)=5.65) ChromHMM chromatin states and the K562 ATF4 ChIP-seq peak. Within the five ATAC-seq peaks (highlighted), presence of motifs was identified for four TFs with increased footprint score in WT (red bar) and for another 17 TFs with decreased footprint score in WT (green bar). ATF4 motif logo is reverse complemented to match the plus strand on hg38 reference genome. TssFlnkD, flanking TSS downstream; Enh, enhancer. **J.** qPCR showing the expression of *ATF4* and *ASS1* following transfection with control siRNA (siCtrl) or *ATF4*-targeting siRNA (siATF4) in U266B1 and KMS12BM cell line. **K.** Co-immunoprecipitation (IP) of cyclin D1 or CBP in KMS12BM cells, followed by western blotting for CBP, cyclin D1 and CDK4. Input lysates and IgG controls are shown. **L.** qPCR showing the expression of *CREBBP, EP300, ATF4* and *ASS1* following transfection of control siRNA (siCtrl) or combined *CREBBP*- and *EP300*-targeting siRNAs (siCREBBP and siEP300, respectively) in U266B1 and KMS12BM cell line. **M.** RNA-seq from CoMMpass cohort (CD1 n=36; CD2 n=99; HRD n=379) and Mayo Clinic cohort (CD1 n=32; CD2 n=107; HRD n=301), respectively. Each point represents the average expression of the seven ATF4 target genes per sample. For proteomic data from U266B1 WT, KO1 and KO2, each point represents the protein expression level of each gene in each of the 3 technical replicates. For published proteomic data from MM patients (t(11;14) n=19; HRD n=49) ^32^, each point represents the average expression of ATF4 target genes per sample. Only four of the seven genes (*ASNS*, *PHGDH*, *PSAT1*, and *SHMT2*) that have proteomic data are included. P value is from two-sided Wilcoxon rank-sum test. HRD, hyperdiploid.

Within t(11;14), the UAMS molecular classification distinguishes CD1 and CD2 subtypes ^25^. The CD2 subtype has a different gene expression profile and retains B cell-like expression, including *MS4A1* (CD20) and *PAX5,* which is absent in the CD1 subtype (**Supplementary Table 7, Supplementary Figure 3A, B**). *ASS1* expression varied across t(11;14) cases and was higher in CD1 than CD2 (log_2_FC = 4.08 and *P =* 4.31×10^-67^ in CoMMpass; log_2_FC = 3.90 and *P =* 4.21×10^-68^ in Mayo Clinic cohort, **Figure 3B**), consistent with previous reports ^25^. Within the UAMS validation co **Supplementary Table 7** hort, expression of *ASS1* was also higher in CD1 than CD2 (two-sided Welch’s t-test, P < 0.001; Cohen’s d = 1.23) (**Figure 3B, Supplementary Figure 3C**).

Consistent with a role for cyclin D1 in regulating *ASS1* expression, U266B1 WT cells had increased *ASS1* expression (log_2_WT/KO=2.2, p < 0.0001, **Figure 2F**, **Figure 3A, Supplementary Table 3**) and ASS1 protein (log_2_WT/KO=1.8, p < 0.0001, **Figure 3C, Supplementary Table 4.1**) relative to both KO clones. This was accompanied by increased H3K27ac signal at the *ASS1* locus in WT compared to U266B1 KO cells (**Figure 3D**) consistent with enhanced transcriptional activity in WT.

We next expressed Flag-tagged cyclin D1 in KO cells. Cyclin D1 re-expression of cyclin D1 increased ASS1 levels in both KO1 and KO2 clones while overexpression of cyclin D1 in WT cells did not increase *ASS1* expression (**Figure 3E**). Next, we targeted degradation of cyclin D1 using a DNA-templated spatially controlled proteolysis targeting chimeras (DTAC) ^26^ in U266B1 and KO cells. This resulted in reduced cyclin D1 and ASS1 protein levels following DTAC treatment in WT, but not in KO cells (**Figure 3F**) supporting a positive association between cyclin D1 and ASS1 levels in t(11;14) MM.

### Epigenetic state varies across cell types at the *ASS1* locus

We next examined chromatin states at the *ASS1* locus using ChromHMM. Based on the EpiATLAS reference epigenome data ^18^, the *ASS1* promoter exhibited features of a bivalent or poised promoter state (TssBiv) marked by overlapping H3K4me3, H3K4me1 and H3K27me3 signals. A similar chromatin configuration was observed across multiple hematologic malignancies, including MCL. In contrast, the *ASS1* promoter in most MM samples displayed an active chromatin state (“TssA” state shown in bright red, **Supplementary Figure 4A**), characterized by depletion of H3K27me3 and enrichment of active histone marks, which was also active in other cells including acute promyelocytic leukemia (APL), as previously reported ^27^, (**Supplementary Figure 4A, B**).

We evaluated the ChromHMM state in relation to *CCND1* and *ASS1* expression across MM subtypes using PDX samples. The active Tss state was present at the *CCND1* promoter in t(11;14) and in one case with HRD (**Figure 3G**) and this active state was associated with increased *CCND1* expression. *ASS1* expression was elevated in t(11;14) MM compared with other MM subtypes, including t(14;16), HRD and hyperhaploid. Both *ASS1* expression and the active Tss chromatin state at the *ASS1* promoter were increased in the CD1 subtype compared with the CD2 subtype (**Figure 3G).** Within the PDX samples, the CD1 subtype was associated with reduced expression of *MS4A1* (CD20) and *PAX5* in comparison to the CD2 subtype (**Supplementary Figure 3D-E**). *ASS1* expression was also increased in t(4;14) PDX samples, consistent with the elevation observed in patient cohorts (**Figure 3A, Supplementary Figure 3C**) and this elevated expression was also associated with the active Tss state (**Figure 3G)**.

### ATF4 is associated with increased *ASS1* expression

Of the TFs with increased footprint scores in U266B1 WT (**Figure 2J**), five (*ATF4*, *CEBPB*, *CEBPG*, *BATF3* and *ATF3*) positively correlated with *ASS1* expression across both t(11;14) patient cohorts (**Figure 3H**) and similar expression patterns during normal plasma cell differentiation, with higher expression in pre-plasmablasts (**Supplementary Figure 3F**).

Analysis of five ATAC-seq peaks across the *ASS1* promoter and gene-body identified DNA binding motifs for four TFs with increased footprint scores (ATF4, NFIL3, JUN and HLF) and another 17 TFs with decreased footprint scores in WT compared to KO cells (**Figure 3I**).

The ATF4 motif was present in an active enhancer in U266B1 cells, located ∼3 kb downstream of the *ASS1* TSS with enrichment of H3K27ac and depletion of H3K4me3. This enhancer showed increased H3K27ac signal in WT versus KO cells (log_2_WT/KO = 1.38, *P =* 4.15×10^-7^), consistent with increased *ASS1* expression (log_2_WT/KO = 2.22, *P =* 1.63×10^-13^) (**Figure 3I**). CUT&RUN data revealed strong ATF4 binding to this enhancer in U266B1 WT, with reduced signal in KO (**Figure 3I**). The same enhancer is active in the *ASS1-*expressing K562 line, where ChromHMM indicates the ATF4 motif within an active enhancer (Enh), and ChIP-seq confirms ATF4 binding (GSE127432) ^28^, similar to other cell types including THP-1 ^29–31^, indicating a shared ATF4 binding site within this enhancer (**Figure 3I**).

Transient siRNA-mediated knockdown of *ATF4* resulted in reduction of *ASS1* in both U266B1 (p < 0.0001) and KMS12BM (p < 0.001) lines (**Figure 3J**) while *ATF3*, *CEBPB, CEBPG* and *BATF3* knockdown produced little or no reductions in *ASS1* expression (**Supplementary Figure 3G**). Because H3K27ac is deposited by CBP/p300, we evaluated whether these acetyltransferases maintain *ASS1* expression. Cyclin D1 associated with CBP in KMS12BM (**Figure 3K**), but not in U266B1 (data not shown) consistent with lower CBP levels in U266B1 (**Supplementary Figure 1E**). Combined *CREBBP* and *EP300* knockdown reduced *ASS1* expression in KMS12BM (**Figure 3L**) but not in U266B1.

Seven ATF4 target genes (*ASNS*, *PHGDH*, *PSAT1*, and *SHMT2*, plus *TRIB3, DDIT3, and SLC7A11*) also showed higher expression in CD1 versus CD2 or HRD cases (*P =* 3.60×10^-18^ -6.82×10^-15^). Four genes with proteomic data (ASNS, PHGDH, PSAT1, and SHMT2) were elevated in U266B1 WT versus *CCND1* KO1 and KO2 (*P =* 3.63×10^-5^ and 3.64×10^-5^) and in patients with t(11;14) versus with HRD (*P =* 6.48×10^-4^) (**Figure 3M**). Cyclin D1 may promote amino acid synthesis and transport in CD1 t(11;14) MM through ATF4.

### Elevated *ASS1* expression is associated with increased arginine synthesis and poor survival in MM

Metabolomic profiling demonstrated increased arginine and ornithine and reduced citrulline and aspartic acid in WT compared to KO cells (**Figure 4A**), consistent with higher *ASS1* expression in WT cells. Consistent with reduced *ASS1* expression in KO1 compared to KO2 (**Figure 3A,D**), KO1 cells also had lower arginine and ornithine and elevated aspartic acid levels compared to KO2 (**Figure 4A**).

**Figure 4:**
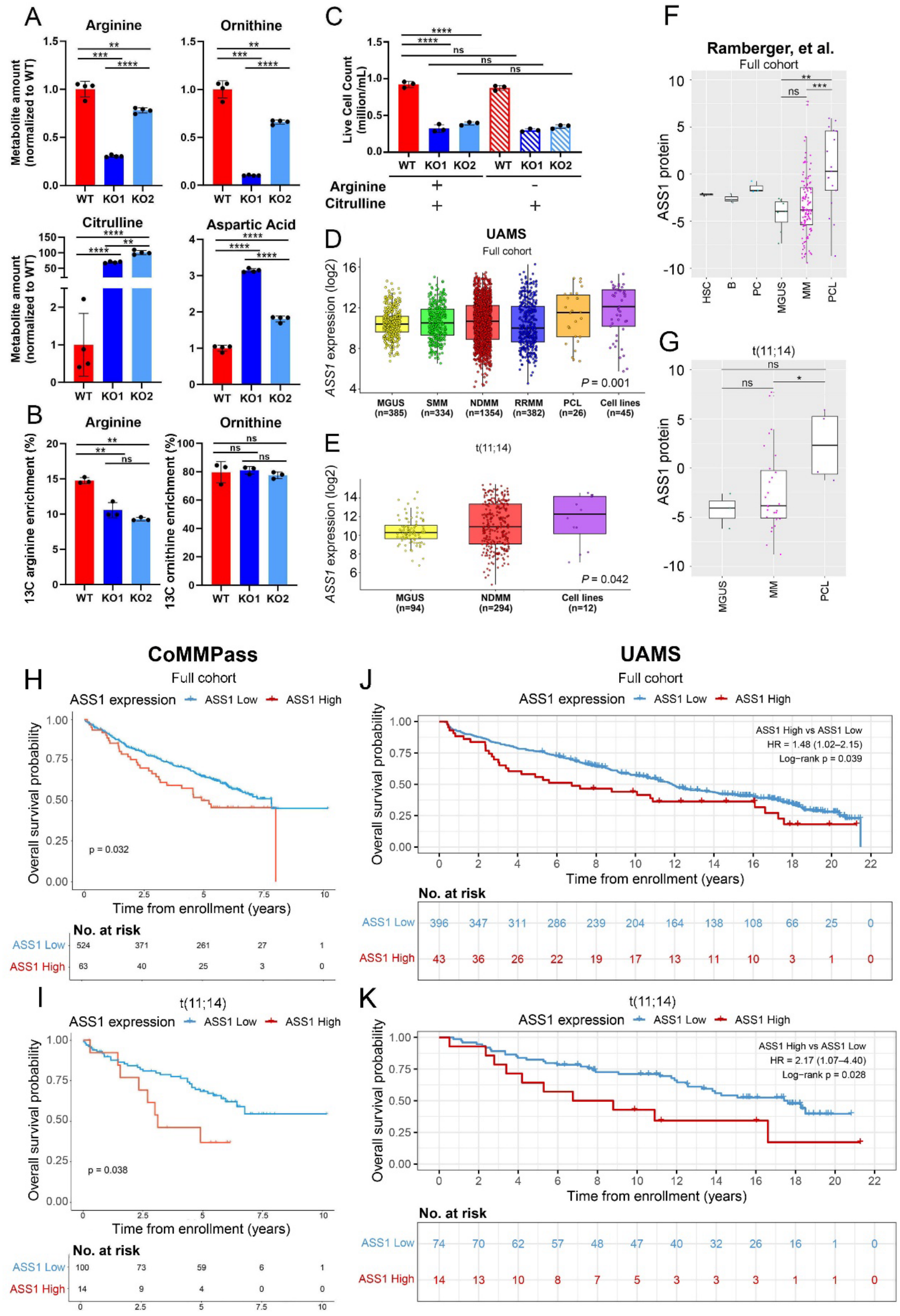
Cyclin D1 is associated with increased arginine production, an amino acid associated with cell growth and poor overall survival probability. **A.** Metabolomics data demonstrating altered metabolites in U266B1 KO cells compared to WT. **B**. ^13^C enrichment of intracellular arginine and ornithine after incubation with ^13^C-arginine in WT and KO. **C.** Differences in cell counts between U266B1 WT and KO in relation with arginine availability. Cells were seeded at 0.3 million/mL and grown in media with or without arginine. 1 mM citrulline was added. Cells were counted at the end of the experiment. Each point represents the mean of three technical replicates; error bars indicate standard deviation. Statistical significance is based on two-sided unpaired Student’s t-test, shown as ****p < 0.0001, ***p < 0.001, **p < 0.01, *p < 0.05, or non-significant (ns, p ≥ 0.05). **D.** Boxplots comparing *ASS1* expression across samples from patients with monoclonal gammopathy of undetermined significance (MGUS; n = 385), smoldering multiple myeloma (SMM; n = 334), newly diagnosed multiple myeloma (NDMM; n = 1,354), relapsed/refractory multiple myeloma (RRMM; n = 382), and plasma cell leukemia (PCL; n = 26), together with myeloma cell lines (n = 45). A total of 2,526 samples were evaluated. Expression was quantified using Affymetrix probe set 207076_s_at. PCL expression intensities were log_2_-transformed to facilitate comparison with the other datasets. Boxes indicate interquartile ranges with median lines, and individual points represent samples. *ASS1* expression varied across sample groups (Kruskal–Wallis P = 0.001). **E.** ASS1 expression was evaluated in 400 samples classified as t(11;14), including MGUS (n = 94), NDMM (n = 294), and myeloma cell lines (n = 12). ASS1 expression was measured using Affymetrix probe set 207076_s_at. Boxplots display medians and interquartile ranges, with individual points representing samples. Expression distributions differed across the three groups (Kruskal–Wallis P = 0.042). **F.** ASS1 protein levels across healthy and disease stages in the publicly available Ramberger et al. proteomic dataset ^32^. P value is from two-sided Wilcoxon rank-sum test: MM vs. PCL (5.22×10^-4^), MM vs. MGUS (0.4808), and PCL vs. MGUS (8.52×10^-3^). **G.** ASS1 protein levels in the t(11;14) subset. Wilcoxon rank-sum test p value: MM vs. PCL (0.0456), MM vs. MGUS (0.5537), and PCL vs. MGUS (0.0571). HSC, hematopoietic stem cells; B, CD19+ B cells; PC, CD138+ plasma cell. **H-I.** Kaplan-Meier plot displaying overall survival (OS) between high *ASS1* expression and low *ASS1* expression in patients with NDMM in the full CoMMpass cohort (n=587) in **H** and in the t(11;14) subset (n=114) in **I.** High and low *ASS1* expression were defined as values above and at or below the 90^th^ percentile, respectively. In H, patients were divided into *ASS1*-high (n = 63) and *ASS1*-low (n = 524) groups using a 90 percentile cutpoint of *ASS1* expression. In I, patients were divided into *ASS1*-high (n = 14) and *ASS1*-low (n = 100) groups using a 90 percentile cutpoint of *ASS1* expression. Blue and red curves represent *ASS1*-low and *ASS1*-high groups, respectively. Tick marks indicate censored observations, and numbers at risk are displayed beneath the curves. **J-K.** Kaplan-Meier plot displaying OS between high *ASS1* expression and low *ASS1* expression in patients with NDMM enrolled in the TT3a and TT3b treatment protocols in the full UAMS cohort (n=439) in **J** and in the t(11;14) subset (n=88) in **K**. In **J**, patients were divided into *ASS1*-high (n = 43) and *ASS1*-low (n = 396) groups using an outcome-optimized expression cutpoint of 13.29755. In **K**, two *ASS1* expression thresholds were investigated: a t(11;14)-specific outcome-optimized cutpoint (13.44654) and the previously established overall-NDMM cutpoint (13.29755). During complete follow-up, the t(11;14)-specific cutpoint demonstrated a similar association (HR = 2.17; 95% CI, 1.07–4.40; log-rank P = 0.028). Blue and red curves represent *ASS1*-low and *ASS1*-high groups, respectively. Tick marks indicate censored observations, and numbers at risk are displayed beneath the curves.

Stable isotope tracing with ^13^C-arginine in the medium also showed higher enrichment of intracellular arginine in WT compared to KO cells (p < 0.01) (**Figure 4B**), suggesting that cyclin D1 may also support arginine transport from the medium into the cell. Expression of arginine transporters *SLC7A1*, *SLC7A2*, *SLC7A3*, *SLC7A6* and *SLC7A7* did not differ between WT and KO cells (**Supplementary Table 3**). However, expression of SLC3A2 (CD98), the chaperone required for surface expression of several amino acid transporters, was higher in WT vs. KO cells (p<0.001) (**Supplementary Table 4**), with increased surface median fluorescence intensity by flow cytometry (p < 0.01) (**Supplementary Figure 3H**). Thus, cyclin D1 appears to support both ASS1-dependent synthesis and SLC3A2 uptake of arginine and other amino acids (**Supplementary Figure 5**).

We next asked whether cyclin D1-supported arginine synthesis enabled WT cells to grow in the absence of arginine. Arginine-depleted medium reduced cell growth (**Supplementary Figure 3I**) and S-phase entry (**Supplementary Figure 3J**) in both WT and KO cells. However, when medium was supplemented with citrulline, the substrate for ASS1, WT cells had a similar live cell count with or without arginine (**Figure 4C**). In contrast, KO cells had reduced cell growth in both conditions (**Figure 4C**).

*ASS1* expression increased across the disease continuum in the full UAMS ((Kruskal–Wallis P = 0.001) (**Figure 4D**) and t(11;14) cohorts (Kruskal–Wallis P = 0.042) (**Figure 4E**). A similar pattern was found at the protein level in the Ramberger et al. dataset ^32^ demonstrating elevated ASS1 protein in plasma cell leukemia than MM (Wilcoxon rank-sum test *P =* 5.22 x 10^-4^, **Figure 4F**) and in t(11;14) (*P =* 0.046, **Figure 4G**).

High *ASS1* expression was associated with poor overall survival in the full CoMMpass (90^th^ percentile cutpoint, log-rank *P* = 0.032, **Figure 4H**) and in t(11;14) subgroup (log-rank *P* = 0.038, **Figure 4I**), as well as in the UAMS cohort, using an outcome-optimized cutpoint in the full cohort (log-rank *P* = 0.039, **Figure 4J**) and in t(11;14) subgroup (log-rank *P* = 0.028, **Figure 4K**). P-values are exploratory because the cutpoint was selected using survival outcomes from the same cohort.

As a continuous predictor (per TPM in CoMMpass and per microarray unit in UAMS), each 1-unit increase in *ASS1* expression was associated with a HR for death of 1.04 in a univariate analysis in CoMMpass (*P* = 0.0052), 1.05 after adjustment for age, sex and race*, TP53* deletion and 1q gain (*P* = 0.035) and 1.07 within t(11;14) (univariate *P* = 0.018, adjusted *P* = 0.042, **Supplementary Table 8.1**).

In UAMS cohort, increase *ASS1* expression was associated with a HR for death of 1.05 in univariate analysis (P = 0.093) and 1.06 after adjustment for age, sex and race (*P* = 0.039) (**Supplementary Table 8.2**). With administrative censoring at 10 years, the association between *ASS1* expression and HR of death was stronger after adjustment for age, sex and race*, TP53* deletion and 1q gain (HR = 1.09, *P* = 0.036) (**Supplementary Table 8.3**). Within t(11;14), HRs were above 1 but did not reach statistical significance likely due to the smaller subgroup size.

## DISCUSSION

We describe an RB-independent, non-canonical transcriptional role for cyclin D1 in t(11;14) MM in two independent MM patient cohorts, PDX models and in a novel t(11;14) cyclin D1 knockout cell line, with *ASS1* validation in a third (UAMS) patient cohort. Cyclin D1 loss altered chromatin accessibility and histone modifications, with concordant changes in gene expression, including *ASS1.* Specifically, within the *ASS1* locus, cyclin D1 loss reduced H3K27ac levels at the ATF4 motif-containing active enhancer, supporting epigenomic regulation of *ASS1*, and the production of arginine and other amino acids in MM downstream of cyclin D1.

In MCL, cyclin D1 drives global transcriptional downregulation, thought to be due to RNA Pol II pausing, impairing transcription elongation ^11^ and *CCND1* silencing increased the proportion of upregulated and total RNA ^11,12^. A similar pattern was observed in our MM patient cohorts, where only 33.6% of the DE genes were upregulated in the *CCND1*-high vs. *CCND1*-low comparison, suggesting that high cyclin D1 expression in primary MM cells is also associated with global transcriptional downregulation. However, in U266B1, over two-thirds of the DE genes were upregulated in WT relative to KO, which suggests that in this RB-null model, cyclin D1 appears to be associated with transcriptional activation. Taking the overlap of the genes differentially expressed in the primary MM samples and the U266B1 line allowed us to identify a cyclin D1 transcriptional program that is independent of RB, including the *ASS1* gene. A limitation of this study is most functional studies such as like chromatin changes and cell growth evaluations were done in these RB-null cells.

The underlying epigenetic mechanisms also differ between MCL and MM. In MCL, over half of cyclin D1 ChIP-seq peaks localized to gene promoters enriched with H3K4me3, with occupancy correlating with expression, indicating that chromatin changes occurred primarily in proximal regulatory regions ^11^. In MM, cyclin D1 KO was associated with loss of H3K27ac and gains of H3K4me1/3 and chromatin accessibility, with most differential peaks located more than 2 kb away from the nearest TSSs, suggesting that chromatin remodeling in MM occurred predominately in distal regulatory regions. These distal chromatin changes may be modulating TF binding, supported by an enrichment of TF binding footprints at differential sites in WT vs. KO cells, including ATF4, a master regulator of cellular response to nutrient and amino acid starvation ^33^. Recruitment of cyclin D1 into chromatin may be through intrinsically disordered domains that associates with modified histones independent of CDK4/6 activity ^10^.

Many tumors are arginine auxotrophic, relying on extracellular arginine for growth, mostly due to low or no *ASS1* expression resulting from frequent promoter hypermethylation ^24,29,34,35^. Some tumors tolerate arginine depleted conditions by upregulating *ASS1* for *de novo* arginine synthesis ^24,29^. In AML, *ASS1* expression is induced epigenetically through ATF4 and CEBPβ binding at an H3K27ac-enriched active enhancer ^29^. Similarly, in MM with t(11;14), high *ASS1* expression was identified in the CD1 versus CD2 subgroup in three cohorts and in U266B1 WT versus KO cells. The *ASS1* promoter was marked with an active TSS chromatin state, and the same enhancer described in AML ^29^ was enriched with H3K27ac in U266B1 WT. High *ASS1* expression was not restricted to t(11;14) MM as t(4;14) also express *ASS1* suggesting this mechanism extends to other MM subtypes. *ASS1* expression may be context dependent and not uniformly silenced in all hematopoietic cells, potentially enabling some malignancies to be self-sufficient for arginine rather than arginine auxotrophic ^29,36^.

The prognostic role of ASS1 appears to be cancer type dependent ^37^. In some solid tumors, ^34,37–43^, low *ASS1* expression is associated with adverse outcomes consistent with a tumor-suppressing role of ASS1 while in other malignancies ^37,44^ including T-cell acute lymphoblastic leukemia (T-ALL) ^45^, low *ASS1* expression is associated with favorable outcomes, a pattern we found in t(11;14) MM patients.

Multiple lines of evidence support a regulatory role for ATF4 in t(11;14). *ATF4* and *ASS1* expression positively correlate in three MM patient cohorts, siRNA-mediated knockdown of *ATF4* reduced *ASS1* expression suggesting that *ASS1* expression in t(11;14) MM may be epigenetically regulated through a similar mechanism involving ATF4 binding to an H3K27ac-marked active enhancer as reported in AML ^29^. We propose a model whereby cyclin D1 promotes H3K27ac and ATF4 binding at the *ASS1* locus, increasing *ASS1* expression and arginine synthesis, particularly within the CD1 subtype of t(11;14) MM. Future studies will investigate why *ASS1* expression is elevated in the CD1 subgroup. Since cyclin D1 abundance alone may not explain increased *ASS1* expression, other factors such as lineage state or ATF4 activity may modify this relationship. Increased arginine synthesis with *ASS1* expressing cells may provide a metabolic advantage associated with reduced reliance on external arginine.

## ACKNOWLEDGEMENTS

We acknowledge the Mayo Clinic Department of Laboratory Medicine and Pathology and the Mayo Clinic Center for Individualized Medicine for funding the study, and the Mayo Clinic Metabolomics Core for analyzing the amino acid data. B.A.W. is funded by Blood Cancer United (grant 8049-25), U.S. Department of Defense (DOD, CA230482), and The International Myeloma Society. A.M. is supported by the Medical Research Council [UKRI328] and philanthropic donations raised through fundraising initiatives led by Peter McCleave and his family, including contributions from DKMS UK. No DoD funds were used to support the salaries or research contributions of A.M. or D.R. to this study.

## AUTHOR CONTRIBUTIONS

Hu.Y., A.M., S.S., L.B.B. conceived the study, designed the study and wrote the manuscript. L.B.B. and Ak.P. obtained funding from Mayo Clinic to support this work. Hu.Y., A.M., S.S., S.L., D.E.M., H.T., S.N., H.A., M.J., M.D.H., Y.C., T.M.E., Y.L., R.Z., Ab.P., Y.X., J.S.H., K.K.M., Ho.Y., J.P., K.G., T.H., R.K.K., Ak.P., S.T., C.Z.M., M.S., W.G., Ha.Y. performed experiments, collected, analyzed or interpreted data. R.F., P.L.B., E.B., V.R., S.K., F.Z., B.A.W. provided patient samples and clinical data. D.R. contributed to EpiATLAS data acquisition and provided methodological input into the epigenomic analyses. All authors reviewed, edited and approved the final manuscript.

## DATA AVAILABILITY

All raw ChIP-seq, CUT&RUN, ATAC-seq and RNA-seq data generated in U266B1 WT and KO samples will be available in the Gene Expression Omnibus. Mayo raw RNA-seq counts are available as supplementary data.

