## Supplemental methods for "Cyclin D1-driven transcriptional and chromatin remodeling defines a high-risk subgroup of t(11;14) multiple myeloma"

### SUPPLEMENTARY METHODS

#### HUMAN MYELOMA CELL LINE (HMCL) METHODS

##### Human myeloma cell lines (HMCLs)

U266B1 human myeloma cell line (HMCL) was purchased from American Type Culture Collection (ATCC, Manassas, VA, catalog number [cat. no.] TIB-196). Two clones of cyclin D1 knockout (KO) were engineered in U266B1 by Synthego (Redwood City, CA). U266B1 cells were cultured in base medium RPMI-1640 Medium (ATCC, cat. no. 30-2001) with 15% heat-inactivated Fetal Bovine Serum (FBS, Corning, cat. no. 35-010-CV, Corning, NY) and 1% Penicillin-streptomycin (P/S) (Thermo Fisher Scientific, Waltham, MA, cat. no. 15070063). HMCLs KMS12BM (cat. no. CSC-C0558) and KMS12PE (cat. no. CSC-C0606) cells were purchased from Creative Bioarray (Shirley, NY) and cultured in base medium RPMI-1640 Medium with 20% heat-inactivated FBS and 1% P/S. In some experiments, HMCLs were grown in arginine-depleted medium. To generate arginine-depleted medium, RPMI 1640 Medium lacking L-Arginine, L-Leucine and L-Lysine (Sigma-Aldrich, cat. no. R8999-03A) was supplemented with 40 mg/L of L-Lysine monohydrochloride (Sigma-Aldrich, cat. no. L8662) and 50 mg/L of L-Leucine (Sigma-Aldrich, cat. no. L8912) or 1 mM L-Citrulline (Sigma-Aldrich, cat. no.C7629).

Cell line drug treatment assays were performed as described in [1].

##### Generation of Cyclin D1 knockout in HMCLs

Cyclin D1 knockout cells were generated by Synthego Corporation (Redwood City, CA, USA) using CRISPR/Cas9. An A base was inserted within exon 1 of *CCND1* (transcript ID: ENST00000227507.3) in U266B1 and KMS12PE cells with the guide RNA sequence (GCGACGAUCUUCCGCAUGGA) at guide RNA cut location (chr11:69,641,478). As a control, the wild type pool was mock transfected. To generate cyclin D1 KO cells, ribonucleoproteins containing the Cas9 protein and synthetic chemically modified sgRNA produced at Synthego were electroporated into the cells along with a single-stranded oligodeoxynucleotide (ssODN) donor. Editing efficiency was assessed upon recovery, 48 hours post electroporation by extracting genomic DNA, PCR amplification and Sanger sequencing. The resulting chromatograms were processed using Synthego Inference of CRISPR edits software (ice.synthego.com). Monoclonal cell populations were generated from edited cell pools seeded at 1 cell/well using a single cell printer into 96- or 384-well plates and all wells were imaged every 3 days. Clonal populations were screened and identified using the PCR-Sanger-ICE genotyping strategy. For the KMS12PE cell line, no homozygous KO clones could be generated, only heterozygous clones could be identified. The inability to generate cyclin D1 KO clones in KMS12PE suggests a dependency on cyclin D1 for cell growth in this RB pathway-competent cell line (*CCND1* DepMap Gene Summary). From the U266B1 cell line, 2 clones of cyclin D1 knockout were generated: clone B3 (KO1) and clone H2 (KO2). Knockout cell lines were confirmed to be mycoplasma free and related to parental U266B1 cell line using short tandem repeat testing and copy number assessment (**Supplementary Figure 1A**).

#### Cell cycle analysis of HMCLs

EdU (5-ethynyl-2′-deoxyuridine), supplied with Click-iT™ Plus EdU Alexa Fluor 647 Flow Cytometry Assay Kit (Thermo Fisher Scientific, cat. no. C10634), was diluted in phosphate buffered saline (PBS) to a final concentration of 10 mM and stored at -20°C. Approximately $2x10^6$ cells were labeled by the addition of EdU at a concentration of 10µM for 3 hours. Cells were centrifuged at 400xg for 5 minutes, washed with 3mL 1% bovine serum albumin (BSA) in PBS, and centrifuged again at 400xg for 5 minutes. Cell pellets were resuspended in 100µL Click-iT™ fixative and incubated in the dark for 15 minutes at room temperature (approximately 20°C) to fix and permeabilize. Cells were washed with 3mL 1% BSA in PBS and centrifuged at 400xg for 5 minutes. Detection of EdU-substituted DNA was performed per manufacturer’s instructions from the Click-iT™ Plus EdU Alexa Fluor 647 Flow Cytometry Assay Kit. Cells were incubated in 100µL reaction cocktail in the dark for 30 minutes at room temperature and washed with 3mL 1x Click-iT™ permeabilization and wash reagent and centrifuged at 400xg for 5 minutes. Cell pellets were resuspended in 500µL FxCycle™ PI/RNase staining solution (Thermo Fisher Scientific, cat. no. F10797) and incubated in the dark for 20 minutes at room temperature. The samples were promptly analyzed using a flow cytometer. Samples stained for EdU and propidium iodide (PI) were analyzed using a three-laser (violet 405nm, blue 488nm, red 640nm) MACSQuant® Analyzer 16 flow cytometer (Miltenyi Biotec, Gaithersburg, MD). EdU-Alexa Fluor 647 was measured upon excitation by the red laser using a 667/30nm bandpass filter and PI was measured upon excitation by the blue laser with a 615/20nm bandpass filter. A minimum of 100,000 events were acquired per experiment in slow rate mode. Data analysis was performed with the Kaluza software platform (Version 2.4, Beckman Coulter, Brea, CA, USA). Singlets were included using FSC-H and FSC-A parameters, and live cells were identified by gating on singlets using SSC-A and FSC-A criteria. Three independent technical replicates were measured for each cell line.

#### Proteomics analysis of HMCLs

#### Tandem mass tag (TMT) labeling for proteomics and phosphoproteomics

The experimental workflow for processing sorted $CD138^+$ plasma cell pellets was adapted from the workflow previously described [2]. Briefly, the cell pellets were lysed in 8 M urea/50 mM triethylammonium bicarbonate pH 8.5 buffer, followed by 3 cycles of probe sonication on ice (10 seconds on/10 seconds off) at 30% amplitude. Both reduction and alkylation of proteins were performed at room temperature using 5 mM dithiothreitol and 15 mM iodoacetamide. Urea concentration was decreased to <1 M by diluting with 50 mM triethylammonium bicarbonate (TEAB) buffer, and proteins were digested overnight with trypsin/LysC (1:25 enzyme-to-protein ratio) at 37°C. Peptides were purified using Sep-Pak C18 cartridges (Waters) and dried. Cell line samples were processed using S-Trap midi columns (Protifi) according to the manufacturer’s instructions [3]. The resulting dried peptides from the U266B1 WT and KO cell lines were resuspended in 100 mM TEAB for TMT labeling using TMTpro reagents (Thermo Fisher Scientific) per the manufacturer’s instructions. After confirming >99% TMT labeling efficiency, peptides were pooled and purified again using Sep-Pak C18 cartridges.

#### Basic pH reversed-phase liquid chromatography (RPLC) fractionation and phosphopeptide enrichment

The pooled TMT-labeled peptide mixture was dissolved in 200 µL of 5 mM ammonium formate (pH 8.5) and fractionated using a Dionex Ultimate 3000 RS HPLC system equipped with an XBridge BEH C18 column (4.6 × 250 mm; Waters). Solvent A consisted of 5 mM ammonium formate (pH 8.5) in water, and solvent B consisted of 5 mM ammonium formate (pH 8.5) in 90% acetonitrile. Peptides were separated with a linear gradient from 5% to 60% solvent B over 60 minutes, followed by a 2-minute increase to 80% solvent B, at a constant flow rate of 0.5 mL/min. Eluates were collected into 96 fractions, which were concatenated into 24 fractions and subsequently lyophilized for downstream analysis. Five percent of each fraction was used for global proteomics analysis while the remainder was subjected to phosphopeptide enrichment using Fe(III)-NTA cartridges on Agilent Bravo automated liquid handling platform. Peptides for global proteomic analysis and phosphopeptide enriched fractions were dried and reconstituted in 0.1% formic acid for liquid chromatography–mass spectrometry (LC-MS)/MS analysis.

#### LC-MS/MS data acquisition

Peptides and phosphopeptides were analyzed on an Orbitrap Eclipse Tribrid mass spectrometer connected to Vanquish Neo UHPLC system (Thermo Fisher Scientific). The NanoLC system was operated in a trap-and-elute configuration in which the peptides were first loaded on to a trap column (Halo EXP 2.7 µm C18, Optimize Technologies) using solvent A (0.1% formic acid). Peptides were then separated on an analytical column (PepSep 40 cm × 100 µm, 1.5 µm C18) maintained at 50°C. Peptide separation was achieved using a gradient elution of 5% to 40% solvent B (80% acetonitrile, 0.1% formic acid) for 130 min followed by ramping to 90% for 6 minutes. Finally, the columns were washed in solvent B before the next injection. Orbitrap Eclipse mass spectrometer was operated in real-time search enabled SPS-MS3 data acquisition strategy with a cycle time of 2.5 seconds. MS1 scans were collected with a normalized AGC target of 100%, a maximum injection time of 25 ms with a mass range of 350-1500 m/z. Precursor ions with charge states 2-6 were sequentially isolated based on abundance using a quadrupole mass filter with an isolation width of 0.7 m/z. Isolated precursor ions were fragmented using CID mode with 35 % collision energy. MS2 scans were collected in Ion trap in Turbo mode. The real time search settings include carbamidomethylation at cysteine and TMTpro at lysine and peptide N-terminus as static modifications, oxidation at methionine as variable modification, missed cleavages 1 and a maximum search time of 200 ms. Ten fragment ions were synchronously isolated using 2 m/z isolation width and subjected to further fragmentation in HCD mode with 65% normalized collision energy. The fragment ions for MS3 scans were analyzed in Orbitrap for a mass range of 100-500 m/z, 50,000 resolution and 200 ms injection time. Dynamic exclusion setting was enabled with an exclusion duration of 45 sec and exclusion mass width of 10 ppm. For phosphopeptide-enriched fractions, peptides were separated on NanoLC using similar setting as described for global proteomic analysis. Mass spectrometry analysis was performed in data dependent MS2 mode. MS scans were recorded using the same settings as described above. The precursors ions were sequentially isolated using quadrupole with 1.2 m/z isolation width and subjected to fragmentation in HCD mode (35% normalized collision energy). The MS2 scans were recorded at 30,000 resolution at a maximum injection time setting of 120 ms.

#### Protein identification and relative quantification

Mass spectrometry raw data from proteomic and phosphoproteomic analysis were analyzed using Sequest HT search engine in Proteome Discoverer software (version 2.5). The following parameters were used: human Uniprot protein database, full tryptic cleavage specificity, two missed cleavages, precursor mass tolerance of 10 ppm and fragment mass tolerance of 0.6 Da for global proteomics and 0.02 Da for phosphoproteomic data. Dynamic modifications (Oxidation (M), protein N-terminus acetylation), static modifications (carbamidomethylation (C), TMT modification (peptide N-terminus, K) were included in the analysis. Additionally, phosphorylation (S,T,Y) was specified as a dynamic modification for the phosphoproteomics data. Percolator was used for the false discovery rate (FDR) calculation which was maintained at 1% at protein- and peptide-level. Reporter ion quantitation was performed by integrating the signal with 20 ppm tolerance. Peptide-spectrum matches (PSMs) with an average reporter ion S/N threshold of 10 were used for quantitation. Finally, normalized abundances were calculated by using the total peptide amount option, which were used for further data analysis.

#### Chromatin immunoprecipitation sequencing (ChIP-seq), assay for transposase-accessible chromatin with high-throughput sequencing (ATAC-seq) and data analysis in HMCLs

Library preparation and sequencing of ChIP-seq (H3K4me3, H3K4me1 and H3K27ac) and ATAC-seq libraries in U266B1 WT and *CCND1* KO, as well as data analysis followed the process reported in Tang et al [4]. Data analyses included paired-end read alignments to hg38 with Burrows-Wheeler Aligner (BWA, v0.7.17) [5], post-alignment filtering (mapping quality ≥30 and at least one of the two ends uniquely mapped), and peak calling with narrow peak mode in Model-based Analysis of ChIP-Seq (MACS2, v2.0.10) [6]. For each mark, to generate a list of consensus peaks, we first merged peaks that had at least 1 bp overlapping from WT and KO samples using BEDTools v2.27.1 [7]. Merged peaks were filtered to discard those that are from chrY, present in only a single sample, or within the blacklisted regions [8]. From original peaks of all samples that belong to the same merged peak, we retained the one with the lowest FDR as the representative in the consensus peak list. For ATAC-seq, prior to peak merging, the original peaks, if larger than 500 bp, were trimmed to 500 bp centered on the peak summit. Raw read counts from individual consensus peaks were estimated with BEDTools and normalized across samples using the TMM option in edgeR. Next, we used edgeR to identify differential peaks between WT and *CCND1* KO, at the cutoff of FDR $<0.05$ and absolute fold-change $\geq 1.5$. We further performed k-means clustering with pheatmap to identify the subset of differential peaks that showed consistent changes among replicates. Heatmap of differential peaks was generated with pheatmap, taking TMM normalized $\log_2$(counts-per-million [cpm]) values as the input. Two approaches were used to link a peak to a potential target gene. For proximal peaks located within transcription start site (TSS) ± 2kb of expressed protein-coding genes (TPM ≥0.1), those genes were treated as the potential target genes. If a peak was within TSS ± 2kb of two or more genes, the nearest one was retained. For the distal peaks located > 2kb away from expressed genes, we utilized publicly available Hi-C (GSE63525) [9] and H3K27ac HiChIP data (GSE101498) [10] in GM12878. Paired-end reads were processed with HiC-Pro (v2.10.0) [11]. Cis looping interactions were detected with FitHiChIP (v8.0) [12]] at 5-kb resolution and 1% FDR. Topologically associating domain data in GM12878 were from [12]. To link distal peaks to potential target genes, we utilized publicly available chromatin interaction data (Hi-C and H3K27ac HiChIP) generated in GM12878, using non-differential peaks as the background. For each peak, only expressed genes (TPM $\geq$ 0.1) whose promoters were located at least 15 kb away from peaks and connected via promoter-peak looping interactions within the same topologically associating domain were retained. When multiple candidate genes were associated with a peak, the nearest gene was selected.

#### Cleavage under targets & release using nuclease (CUT&RUN) library preparation, sequencing and data analysis in HMCLs

CUT&RUN was performed according to the instruction manual of EpiCypher CUTANA™ CUT&RUN Assays kit (Durham, NC, 14-1048-24rxn) to compare U266B1 WT with U266B1 Cyclin D1 KO using IgG (DA1E) Isotype Rabbit Monoclonal Antibody Control (CST 66362) and ATF-4 (D4B8) Rabbit Monoclonal Antibody (CST 11815). The concentration and size distribution of CUT&RUN DNA were assessed with Qubit fluorometry (ThermoFisher Scientific, Waltham, MA) and the Agilent Fragment Analyzer (Agilent Technologies, Santa Clara, CA). Using the NEBNext Ultra II DNA library Prep Kit for Illumina (New England Biolabs, Ipswich, MA), libraries were prepared according to the manufacturer's protocol and a 1:15 dilution of the adaptors. The concentration and size distribution of the completed libraries were determined with Qubit fluorometry and the Bioanalyzer (Agilent Technologies, Santa Clara, CA). The final libraries were pooled and sequenced in one lane of a NovaSeq X Series 1.5B flow cell (Illumina, San Diego, CA). Following Illumina's standard protocol for the NovaSeq X Plus, the flow cell was sequenced using paired-end 50 bp reads and NovaSeq Control X Plus Software v1.4.0. Base-calling was performed using Illumina’s RTA version 4. CUT&RUN data were analyzed following the method for ChIP-seq described above, except that raw reads were aligned to a concatenated reference sequence from hg38 and E.coli (U00096.2), from which reads aligned to hg38 were extracted.

#### Transcription factor (TF) footprint analysis from ATAC-seq data in HMCLs

We used TOBIAS v0.16.1 [13] to estimate differentially bound TF motifs from differential ATAC-seq peaks between U266B1 WT and *CCND1* KO. Non-redundant TF motif position frequency matrices were downloaded from JASPAR database (2024 CORE vertebrates; https://jaspar.elixir.no/download/data) [14]. Only motifs from TFs with expression TPM $\geq 0.1$ in U266B1 WT or KO were retained. To start the analysis, we combined ATAC-seq BAMs from the two WT replicates and separately from the two KO replicates. The two combined BAMs had comparable number of pairs of reads (63.9 million in WT and 63.7 million in KO) and were directly used as inputs for TOBIAS without subsampling. The ATACorrect module was used to correct sequence bias of Tn5 transposase to generate bias-corrected signals, followed by the estimation of footprint scores with the FootprintScores module. The BINDetect module was then used to identify TFs with differential footprint scores across the differential ATAC-seq peaks. Only significant TFs labeled with “TRUE” in the output list were retained. Finally, genomic positions of significant TF motifs in ATAC-seq peaks were identified with the TFBScan module.

#### DNA copy-number profile from ChIP-seq input library of HMCLs

ChIP-seq input data from two WT and two KO U266 samples were processed using the CNVRobot pipeline (v4.2, https://github.com/AnetaMikulasova/CNVRobot) to estimate genome-wide DNA copy number profiles. Briefly, sequencing coverage from mapped reads was collected in 1-kb genomic intervals using GATK CollectReadCounts (v4.6.1.0). Read counts were standardized using GATK DenoiseReadCounts with correction for GC content, normalization to the sample median coverage, and log2-ratio transformation. Due to low-coverage of the ChIP-seq input data, DNA copy-number state was estimated by a bin-level noise-adaptive moving average rather than standard segmentation algorithm. Copy-number profiles were visualized using the karyoploteR (v1.32.0) R package.

#### Western blotting of HMCLs

Cells were washed with ice-cold PBS and lysed in RIPA with HALT protease/phosphatase inhibitor. The clear protein lysates were quantified using the Pierce BCA Protein Assay Kit (Thermo Fisher Scientific, cat. no. 23227). Cell lysates were denatured for 10 min before analyzed by western blot. The lysates were loaded in pre-cast 4-20% gradient SDS-PAGE gels (Bio-Rad Laboratories, Hercules, CA) to separate proteins based on protein size followed by semidry transfer to nitrocellulose membrane (Bio-Rad). Membranes were blocked in Bio-Rad EveryBlot blocking buffer for 10 min and incubated with primary antibodies at 4°C overnight. Primary antibodies against GAPDH (cat. no. 5174), ASS1 (70720), CCND1 (2922), and Fluorochrome conjugated secondary anti-rabbit IgG (DyLight® 800 4X PEG Conjugated, 5151) were all purchased from Cell Signaling Technology (CST). Following incubation with secondary antibodies for 1 hour, western blots were developed with Odyssey (LI-COR) imager.

#### Electroporation of DNA-templated spatially controlled proteolysis targeting chimeras (DTAC) of HMCLs

DTAC targeting cyclin D1 was freshly synthesized and characterized as described in our previous study [15]. U266B1 WT and KO cells were cultured in RPMI-1640 medium (ATCC, cat. no. 30-2001) supplemented with 15% FBS and 1% P/S under standard culture conditions. Cells in the logarithmic growth phase were harvested, washed twice with 1× PBS, and counted using an automated cell counter. For each electroporation reaction, $2 \times 10^6$ cells were resuspended in SF Solution from the SF Cell Line Nucleofector® Kit (Lonza, cat. no. V4XC-2024, Walkersville, MD). DTAC was prepared immediately prior to electroporation and added to the cell suspension at a final concentration of 50 nM or 100 nM. Electroporation was performed using the Lonza 4D-Nucleofector™ System with program settings optimized for human suspension cell lines according to the manufacturer’s recommendations. As a control, cells were electroporated with a DNA duplex lacking the ligand conjugate. Immediately after electroporation, cells were transferred to pre-warmed complete growth medium and allowed to recover under standard culture conditions. Cells were harvested after 48 hours, lysed, and subjected to immunoblot analysis. ASS1 (Cell Signaling Technology, cat. no. 70720S; 1:10,000 dilution) and cyclin D1 (Abcam, cat. no. ab16663; 1:3,000 dilution) protein levels were assessed by Western blotting.

#### Co-immunoprecipitation (Co-IP) of HMCLs

To pull down endogenous cyclin D1 protein and its interacting proteins, an amine-reactive resin (Pierce Co-IP kit, cat. no. 26149) contained in Pierce Spin Columns were used. Co-IP columns were prepared by covalently coupling anti-cyclin D1 antibody produced in rabbit (Cell Signaling Technology Inc [CST], cat. no. 66467) to AminoLink Plus Resin, following the manufacturer’s instructions. IP with anti-rabbit IgG isotype antibody (CST, cat. no. 49077) coupled to AminoLink Plus Resin was used as negative control. Millions of KMS12BM cells were harvested and lysed with moderate strength Pierce™ IP Lysis Buffer (CST, cat. no. 87788) with Halt Protease and Phosphatase Inhibitor Cocktail (CST, cat. no. 78442). Lysates were incubated in IP columns overnight at 4°C and then washed with lysis buffer before elution with Pierce™ Gentle Ag/Ab Elution Buffer pH 6.6 (CST, cat. no. 21027) by centrifuging for 2 min at 4°C. Eluted samples were centrifuged through prewashed Zeba™ Spin Desalting Columns (CST, cat. no. A57766). The desalted eluted samples were mixed with Blue Loading Buffer (CST, cat. no. 7722) to run in SDS-PAGE gels, transfer and blot in nitrocellulose membrane then probe for CCND1 (CST, cat. no. 55506) and CBP (CST, cat. no. 7389) proteins.

#### Cyclin D1 overexpression by lentiviral infection in HMCLs

The *CCND1* open reading frame (ORF) (**Supplementary Table 1A**) encoding the canonical long form of cyclin D1 (D1a) was synthesized with an N-terminal 3xFlag tag and C-terminal internal ribosome entry site (IRES)-green fluorescent protein (GFP) Spark cassette. This construct and a no-ORF control were biosynthesized by Sino Biological (Houston, Texas) and ligated into the lentiviral plasmid pLV-MCS-IRES-GFPSpark®. Ligated plasmids were transformed and single colonies were picked and verified by Sanger sequencing.

Lenti-X 293T cells were used to generate lentiviral particles. Lenti-X 293T cells (Takara Bio, San Jose, CA, cat. no. 632180) were cultured in 90% of base medium Dulbecco’s Modified Eagle’s Medium (DMEM) with high glucose (4.5 g/L), 4 mM L-glutamine, and sodium bicarbonate (Sigma-Aldrich, cat. no. D5796, St. Louis, MO), with addition of 10% FBS, 100 units/mL penicillin G sodium, 100 µg/mL streptomycin sulfate, and 1 mM sodium pyruvate (Sigma-Aldrich, cat. no. S8636). Lenti-X 293T cells were transfected with lentiviral plasmids pLV-3xFlag *CCND1*-IRES-GFPSpark® or pLV-3xFlag-IRES-GFPSpark®, together with packaging plasmids (gag-pol, vsvg, rev) from Lenti-X™ Packaging Single Shots (VSV-G) (Takara Bio, cat. no. 631275) per manufacturer's protocol. Viral particles were harvested 48 and 72 hours post transfection. Lentiviral stocks were titered using Lenti-X™ GoStix™ Plus (Takara Bio, cat. no. 631280). Two clones of U266B1 cyclin D1 KO engineered cells ($3 \times 10^6$) were infected either with *CCND1* or control lentiviral particles using 8 ug/ml concentration of polybrene (Sigma-Aldrich, St. Louis, MO). The cells were incubated overnight at 37 °C, centrifuged to remove supernatant and grown in fresh media for one week prior to cell sorting. Cells expressing GFP were sorted either using fluorescence-activated cell sorting (FACS) on a BD FACSAria™ or a MACSQuant® Tyto® Cell Sorter (Miltenyi Biotec, Gaithersburg, MD). Cultured cells were harvested and resuspended in ice-cold PBS supplemented with 1% FBS to maintain viability. Instrument settings were optimized using unstained control cells and GFP-positive control cells. Forward scatter (FSC) and side scatter (SSC) parameters were used to exclude debris and doublets. GFP fluorescence was detected using a 488 nm excitation laser and a 525/50 nm bandpass filter. GFP-positive and GFP-negative populations were gated and sorted under sterile conditions into collection tubes containing pre-warmed culture medium. For the Tyto® sorting, cultured cells were pelleted and resuspended in RPMI 1640 medium with no phenol red and 10% FBS to maintain viability, and GFP-positive and GFP-negative populations were gated and sorted into a sterile, single-use, closed-system consumable MACSQuant® Tyto® Cartridge HS (High Speed) primed with the same media used for resuspension.

#### Nucleofection and RT-qPCR of HMCLs

The SMART pool of 5 specific targeting short interfering RNAs (siRNAs) for TFs *ATF3*, *ATF4*, *CEBPB*, *CEBPG*, and *BATF3* and nontargeting siRNA for negative control were obtained from Horizon (Lafayette, CO). In addition, siRNA for CREBBP (CBP) and EP300 was also performed. U266B1 or KMS12BM cells were transfected using specific targeting siRNAs/non-targeting siRNAs and Amaxa nucleofection reagent (Lonza) in a nucleofector II device following manufacturer's protocol. Cells were harvested after 48 hours of nucleofection and total RNA was extracted for quantification and real-time PCR. Total RNAs were extracted using the RNeasy Mini Kit (Qiagen, Germantown, MD) and measured using NanoDrop with the total RNA normalized to 100ng/µl across samples. Primer sets and PrimeTime qPCR Assay ID for real-time PCR are listed in **Supplementary Table 1B**. PCR reactions were set up with 100 ng of total RNA, 5 µl of 2X SYBR green qPCR master mix (Life technologies, CA, USA), 1 µl of gene specific primer and distilled water up to a final volume of 10 µl per reaction. Real-time PCR reactions were performed in triplicate on the BioRAD Real-Time PCR system CFX 96 (BioRAD, CA, USA). Changes of expression level in knockdown (KD) samples vs. negative control were estimated with the $\Delta\Delta$CT method. *GAPDH* was used as an internal control for expression quantification. Expression levels of target genes and *GAPDH* were tested in cyclin D1 expressing stable U266B1 cyclin D1 KO line samples and negative control or in cells grown in regular media or arginine depleted media by using $\Delta\Delta$CT method in RT-qPCR. Levels of gene expression were compared between triplicates of negative and KD samples using a two-tailed paired Student’s t-test, with p-value $< 0.05$ considered statistically significant.

#### Measurement of amino acids on LC-MS of HMCLs

Amino acids and their metabolites were measured by LC-MS as previously described [16-18]. Briefly, cell pellet was lysed in 50 ml 1X PBS after the addition of an internal standard solution consisting of isotopically labeled amino acids. The supernatant was immediately derivatized with 6-aminoquinolyl-N-hydroxysuccinimidyl carbamate according to Waters’ MassTrak kit. A 10-point calibration standard curve underwent a similar derivatization procedure after the addition of internal standards. Both derivatized standards and samples were analyzed on a Thermo Quantiva triple quadrupole mass spectrometer coupled with a Waters Acquity liquid chromatography system. Data acquisition was done using selected reaction monitoring (SRM) via positive electrospray condition. Concentrations of 42 analytes of each sample were calculated against its respective calibration curve.

#### Metabolic tracing analysis with 13C6 arginine of HMCLs

Cells were incubated with 13C6 arginine for overnight and subjected to metabolite extraction for mass spectrometry analysis. The extent of isotopic $^{13}C$ labeling in arginine (M+6) and ornithine (M+5) were measured by GCMS as 13C6 arginine uptake and 13C labeling on ornithine, respectively. 13C6 arginine incubated cells were quickly rinsed in ice-cold PBS and lysed with 80% methanol. The crude lysates were centrifuged to remove debris. The resulting supernatants were dried with nitrogen gas, dissolved in 100 µL dimethylformamide (DMF), then derivatized with 75 µL N-Methyl-N-(tert-butyldimethylsilyl)trifluoroacetamide (MTBSTFA) + 1% tertbutyldimetheylchlorosilane (TBDMCS) (Regis Technologies, Morton Grove, IL). Samples were incubated at room temperature for 30 minutes and analyzed using an Agilent 7890B GC coupled to a 5977A mass detector. A total of 3 µL of derivatized sample were injected into an Agilent HP-5ms Ultra Inert column, and the GC oven temperature increased at 15°C/min up to 215°C, followed by 5°C/min up to 260°C, and finally at 25°C/min up to 325°C. The MS was operated in split-less mode with electron impact mode at 70 eV. Mass range of 50-700 was analyzed, recorded at 1,562 mass units/second. The peak area/height was measured using Agilent MassHunter Workstation Analysis and Agilent MSD ChemStation Data Analysis software. $IsoPat^2$ software was used to adjust for natural abundance as we performed previously [19]. The mass to charge ratio (m/z) of the following ions were detected as TBDMS derivatives: arginine (m/z 442-448), ornithine (m/z 474-479). The peak area/height was measured using Agilent MassHunter Workstation Analysis and Agilent MSD ChemStation Data Analysis software.

#### Flow cytometry for CD98 surface transporter of HMCLs

Labeled mouse IgG2A anti-human CD98 APC (cat. no. FAB5920A) conjugated antibody was purchased from R&D Systems (Minneapolis, MN). U266B1 WT and cyclin D1 KO cells were incubated with 10 ul of anti-human CD98 APC antibody for 15 minutes on ice in the dark. After staining, cells were washed twice in PBS and then analyzed for surface immunofluorescence using an Accuri flow cytometer (BD Biosciences) and Kaluza Software.

### ADDITIONAL PATIENT COHORTS

#### Healthy B-cell lineage controls

Previously published RNA-seq data were included in this study as healthy controls for gene expression during plasma cell differentiation [20]. This external dataset consisted of triplicates of four cell types, including human memory B cells (MBCs), preplasmablasts (prePB), plasmablasts (PB) and plasma cells (PC), generated using a previously published *in vitro* model of MBC to PC differentiation [21]. Available raw gene-level counts (Gene Expression Omnibus accession number GSE148924) were transformed to $\log_2$(transcript-per-million [TPM]+1) and batch-corrected by limma (v3.62.2) [22] to integrate them with other RNA-seq data.

#### EpiATLAS dataset

Chromatin state data generated using the ChromHMM 18-state model [23] from the EpiATLAS dataset were obtained from the International Human Epigenome Consortium (IHEC) [24].

#### Patient-derived xenografts (PDXs)

To generate MM PDXs [25], primary $CD138^+$ cells from 15 MM patients were injected into rabbit bones implanted subcutaneously into NOD *scid gamma* (NSG) immunodeficient mice [26]. Animals were monitored every four to six weeks using enzyme-linked immunosorbent assay (ELISA) for serum human immunoglobulin and by assessment of engrafted tumor size. PDX tumors were collected for downstream analysis at the humane endpoint or when tumor-burden criteria were reached. All animal procedures were approved by the Indiana University School of Medicine Institutional Animal Care and Use Committee. The MM PDX cohort (n=15) included four cases with t(11;14), four with t(4;14), one with t(14;16), five hyperdiploid (HRD) cases and one hyperhaploid case.

### GENE EXPRESSION ANALYSIS

#### RNA-seq library preparation, sequencing and data analysis

For the Mayo Clinic cohort, RNA-seq was described in Tang, et al. [4]. Total RNA concentration and quality were determined using Qubit fluorometry (ThermoFisher Scientific) and the Agilent Fragment Analyzer (Santa Clara, CA). The total RNA underwent further clean-up with DNase I (Zymo Research, Irvine, CA) treatment and RNAClean XP beads (Beckman Coulter, Indianapolis, IN). Using the Illumina Stranded Total RNA Prep Ligation (San Diego, CA), libraries were prepared with 100 ng of cleaned total RNA according to the manufacturer’s instructions. The concentration and size distribution of the resulting libraries were assessed using the TapeStation D1000 (Agilent, Santa Clara, CA) and Qubit fluorometry. The final libraries were sequenced following Illumina's standard protocol for the NovaSeq X Series 25B flow cell. The flow cell was sequenced as 100 X 2 paired-end reads using NovaSeq Control X Plus Software v1.2. Base-calling was performed using Illumina’s RTA version 4. For RNA-seq from U266B1 KO and WT, paired-end reads were adapter trimmed with Trim Galore (v0.4.4; https://www.bioinformatics.babraham.ac.uk/projects/trim_galore/). Trimmed reads were processed using MAP-Rseq pipeline (v3.1.3) [27]. In brief, reads were aligned to the hg38 genome reference using Spliced Transcripts Alignment to a Reference (STAR v2.6.1c) [28]. Gene raw counts were estimated using featureCounts function in the Subread package (v2.0.6) [29]. For protein-coding genes, raw counts were normalized across samples using the Trimmed Mean of M-values (TMM) option in the edgeR package v4.2.2 [30]. Genes with TPM $<0.1$ in all samples and genes on chrY were filtered out. Before differential analysis, we checked pair-wise correlation among the technical triplicates for each of the two knockout clones, using $\log_2(\text{TPM}+0.1)$ from genes on autosomes. The analysis supported high consistency among triplicates (Pearson $R \geq 0.999$). Thus, for the two knockout clones, we used each gene’s average raw counts in differential analysis. Differentially expressed genes between WT and *CCND1* KO were identified using edgeR, at the cutoff of FDR $<0.05$ and absolute fold-change $\geq 2$. We further performed k-means clustering with pheatmap R package (v1.0.12) to identify the subset of differentially expressed genes that showed consistent changes among replicates. Heatmap of differentially expressed genes was generated with pheatmap, taking $\log_2(\text{TPM}+0.1)$ values as the input.

For CoMMpass and Mayo Clinic cohorts, differential expression analysis was performed with edgeR between *CCND1*-high group (n=135 in CoMMpass and n=136 in Mayo cohort) and *CCND1*-low group (n=107 in CoMMpass and n=126 in Mayo cohort). The former was defined as a group of t(11;14) samples with *CCND1* expression TPM ≥300, while the latter was defined as a group of HRD samples with *CCND1* TPM <30. Only protein-coding genes considered to be expressed with TPM ≥0.1 in at least 20% of the samples were included in the analysis, according to the Genotype-Tissue Expression (GTEx) project guideline (https://gtexportal.org/home/methods). Differential expression analysis was also performed between CD1 (n=36 in CoMMpass and n=32 in Mayo cohort) and CD2 (n=99 in CoMMpass and n=107 in Mayo Clinic cohort) subgroups. The same cutoff was used to extract differentially expressed genes in the patient cohorts. For gene-expression visualization, CoMMpass and U266 RNA-seq were combined after harmonisation of ENSG gene identifiers. Expression values were $\log_2(\text{TPM}+1)$-transformed and batch-corrected using the limma (v3.62.2) R package.

For the PDX samples, gene expression analysis was performed using total RNA-seq (~80 million reads per sample) with Salmon quasi-mapping against the hg38 transcriptome reference and gene-level summarization [31], followed by $\log_2(\text{TPM}+1)$ transformation and limma (v3.62.2) [22] batch correction together with other datasets included in this study.

#### Molecular classification using RNA expression signature

RNA-seq data were used to determine molecular subgroups. A previously described hierarchical clustering model comprising seven molecular subtypes, developed using Affymetrix expression microarray data in MM [32], was applied. RNA-seq data were linked to the Affymetrix microarray probe list extracted from supplementary material for both over- and under-expressed Affymetrix probes. All 700 probes, corresponding to 687 unique probe IDs, were used. Our approach was to assign as many genes as possible from RNA-seq data to each Affymetrix probe. Probe-to-gene mapping was performed by combining the biomaRt (v2.62.1) R package, the UCSC knownToU133 database, and manual assignment by verifying gene symbols from the clustering model table mapped to the same chromosomal locus. Using this approach, 98.7% (678/687) of the Affymetrix U133 microarray probes were assigned to at least one Ensembl gene ID (ENSG). For each RNA-seq dataset (CoMMpass, Mayo Clinic, healthy B cell controls, and U266B1 cell lines), raw gene counts were converted to TPM values. TPM values for multiple ENSG IDs mapping to the same probe were summed to obtain probe-level expression estimates. Probe-level TPM values were transformed to log2(TPM + 1) and mean-centred across samples within each dataset. Molecular subtypes scores were calculated as the sum of centred probe-level expression values weighted by the subtype-specific Significance Analysis of Microarrays (SAM) scores. Samples were assigned to the subtype using their highest score. Associated heatmaps were generated using the ComplexHeatmap (v2.22.0) R package. Metadata (v2.0) were accessed from https://github.com/IHEC/epiATLAS-metadata-harmonization.

#### University of Arkansas for Medical Sciences (UAMS) patient samples and gene expression profiling

Gene expression and clinical data were obtained from the UAMS multiple myeloma research database. Bone marrow plasma cells were enriched from mononuclear cell fractions using anti-CD138 immunomagnetic bead selection, as previously described by Zhan et al. [32]. Plasma cell purity was evaluated by flow cytometry, and gene expression profiling was performed using Affymetrix Human Genome U133 Plus 2.0 microarrays (Affymetrix, Santa Clara, CA now Thermo Fisher Scientific, Waltham, MA). Microarray signal intensities were processed using Affymetrix GeneChip Operating Software (GCOS 1.1) and analyzed following log2 transformation according to previously established UAMS procedures. Pretreatment CD138-selected plasma-cell gene expression profiles were used to investigate *ASS1* expression across molecular subgroups, translocation categories, and disease groups. Publicly available UAMS gene expression datasets are deposited in the National Center for Biotechnology Information Gene Expression Omnibus (GEO) under accession numbers GSE2658, GSE4581, GSE24080, GSE31161, and GSE136400. These repositories include pretreatment expression profiles and additional longitudinal specimens. The present analyses used pretreatment samples from the curated UAMS database for baseline molecular comparisons. Gene expression measurements were integrated with clinical characteristics, treatment information, molecular classifications, and survival outcomes using unique patient and microarray identifiers.

#### Molecular classification and *ASS1* expression analysis of the UAMS cohort

*ASS1* expression was evaluated using Affymetrix probe set 207076_s_at, with probe annotation confirmed against the corresponding gene symbol in the microarray annotation database. Pretreatment CD138-selected plasma-cell samples from patients with newly diagnosed multiple myeloma (NDMM) were classified according to established UAMS molecular subgroups, including CD1, CD2, HY, LB, MF, and MS. CD1 and CD2 are composed of t(11;14) or t(6;14), MS is composed of t(4;14), MF is composed of t(14;16) or t(14;20), HY is composed of hyperdiploidy, LB is mostly hyperdiploidy with low bone disease or no defining translocation. *ASS1* expression was compared across these molecular classifications and among translocation categories comprising t(11;14), t(4;14), combined t(14;16)/t(14;20), HY, LB, and unclassified cases. A separate analysis directly compared *ASS1* expression between CD1 and CD2. Additional analyses evaluated *ASS1* expression across available pretreatment samples from patients with monoclonal gammopathy of undetermined significance (MGUS), smoldering multiple myeloma (SMM), NDMM, relapsed/refractory multiple myeloma (RRMM), and plasma cell leukemia (PCL), as well as established myeloma cell lines. *ASS1* expression was also compared across selected disease groups restricted to cases classified as t(11;14). For PCL specimens represented by untransformed microarray intensities, values were log2-transformed before comparison with other expression datasets. Expression distributions were visualized using boxplots displaying the median, interquartile range, and whiskers extending to 1.5 times the interquartile range. Overall differences among multiple groups were evaluated using the Kruskal–Wallis test. Direct comparisons between CD1 and CD2 were performed using two-sided Welch's t-tests, with Cohen's d calculated using the pooled within-group standard deviation to quantify effect size.

Statistical analyses were performed using R (version 4.6.1), including the *Biobase*, *survival*, *survminer*, and *ggplot2* packages. Differences in *ASS1* expression across multiple molecular or disease groups were evaluated using Kruskal–Wallis tests, whereas direct comparisons between CD1 and CD2 were performed using Welch's two-sample t-tests. Survival analyses employed Kaplan–Meier estimation, log-rank tests, and Cox proportional hazards regression. Hazard ratios (HRs) were reported with 95% confidence intervals (CIs). All statistical tests were two-sided, and P-values were considered nominal unless otherwise specified. Analyses involving outcome-optimized cutpoints were considered exploratory because the threshold-selection procedure was not accounted for in the nominal significance tests. Figures were generated using R and exported in PDF and PNG formats.

### SURVIVAL ANALYSIS

#### Survival analysis of the CoMMpass and Mayo Clinic cohorts

Overall survival (OS) time along with the outcome (0 censored, 1 event) for each patient was recorded. We estimated the association of variable (*ASS1* expression) with OS using a Cox proportional hazards model accounting for the covariate information such as age (numeric), race (0 White, 1 Black), and sex (0 female, 1 male) using R package survival v3.8-6. HR with 95% CI was applied for effect size. Kaplan-Meier curve was generated to visualize survival profiles across subgroups. The test was two-sided with $P < 0.05$ considered statistically significant.

#### Overall survival analysis of the UAMS cohort

Overall survival (OS) analyses were restricted to patients with NDMM enrolled in the TT3a and TT3b treatment protocols who had available pretreatment CD138-selected plasma-cell gene expression profiles and corresponding survival information. Restricting the survival analyses to these protocols provided a more treatment-consistent population for assessing the prognostic significance of *ASS1* expression and molecular subtype classification. OS was defined as the interval from treatment protocol enrollment to death from any cause. Patients without a recorded death were censored at their last available follow-up. Patients with missing or invalid survival information were excluded. The association between *ASS1* expression and OS was evaluated in the overall NDMM population and separately among patients with t(11;14). Kaplan–Meier methods were used to estimate survival probabilities, with differences between groups evaluated using log-rank tests. Cox proportional hazards regression was used to estimate HRs and corresponding 95% CIs. Survival analyses were conducted using the complete available follow-up and repeated with administrative censoring at 10 years. For the latter analyses, follow-up times exceeding 10 years were truncated, and deaths occurring after 10 years were treated as censored observations.

#### *ASS1* expression cutpoint analysis of the UAMS cohort

To investigate the prognostic significance of high versus low *ASS1* expression, an outcome-optimized expression threshold was identified using a maximum log-rank statistic approach. Candidate thresholds were generated from the midpoints between successive unique *ASS1* expression values. Patients were divided into high- and low-expression groups at each candidate threshold, and the corresponding log-rank chi-square statistic was calculated. Candidate thresholds were restricted to those maintaining at least 9% of evaluable patients in each expression group. The threshold producing the maximum log-rank chi-square statistic was selected as the optimal *ASS1* expression cutpoint. The optimal threshold derived from the overall NDMM cohort was subsequently applied to patients with t(11;14). An additional t(11;14)-specific threshold was independently derived using the same procedure within that subgroup. Both the overall NDMM-derived and t(11;14)-specific thresholds were evaluated using complete follow-up and 10-year administrative censoring, without reoptimization for the latter analysis. Kaplan–Meier survival curves were generated for high- and low-expression groups, with HRs and 95% CIs estimated using Cox proportional hazards regression. Because expression thresholds were optimized using survival outcomes within the same dataset, associated nominal P-values were considered exploratory.

#### Continuous and adjusted Cox regression analyses of the UAMS cohort

The association between *ASS1* expression and OS was additionally assessed using continuous Cox proportional hazards regression. *ASS1* expression was modeled as a continuous variable, with HRs representing the relative change in mortality hazard per one-unit increase in microarray expression.

Univariate and adjusted models were evaluated in the overall NDMM population and the t(11;14) subgroup. Three models were constructed: an unadjusted model; a model adjusted for age, sex, and race; and a model additionally adjusted for chromosome 1q gain and deletion of *TP53*, as determined by fluorescence in situ hybridization (FISH). Age was analyzed as a continuous covariate, whereas sex, race, 1q gain, and *TP53* deletion were modeled using the available clinical classifications. Race was analyzed as Black versus White. Patients with missing covariate information were excluded from the corresponding adjusted models. Previously established overall NDMM and t(11;14)-specific *ASS1* expression thresholds were also evaluated as binary predictors in Cox regression models. All analyses were conducted using the complete available follow-up and with administrative censoring at 10 years.

#### PDX SAMPLE PROCESSING

##### PDX sample CUT&Tag analysis

Collected PDX cells were used for cleavage under targets and tagmentation (CUT&Tag) analysis of six histone modifications, including H3K4me1, H3K4me3, H3K27ac, H3K27me3, H3K9me3, and H3K36me3. Sequencing data quality was assessed using deepTools (v3.5.5) [33] including fragment-size distribution analysis, fraction of reads in peaks (FRiP) profiling, and signal-to-noise assessment. Adapter trimming and quality filtering were performed using Trimmomatic (v0.39) [34]. Trimmed reads were mapped to hg38 genome assembly (excluding alternative contigs) using Bowtie2 (v2.5.4) [35], sorted by SAMtools (v1.20) [36], and duplicates were marked by Picard (v2.21.1). SAMtools was further used to remove unmapped reads, as well as secondary, supplementary, low mapping quality (MAPQ $< 30$), and improperly paired alignments. Peaks for each mark were generated using MACS2 (v2.2.9.1)[6] in paired-end mode, applying broad peak calling for H3K4me1, H3K27me3, H3K9me3 and H3K36me3, and narrow peak calling for H3K27ac and H3K4me3. Chromatin states were generated using ChromHMM (v1.26) [37] with 200-bp bin binarization and an 18-state model developed by the Roadmap Epigenomics Consortium [23].

### SUPPLEMENTARY FIGURES

#### Supplementary Figure 1: Cyclin D1 promotes cell proliferation and survival in U266B1 cells.

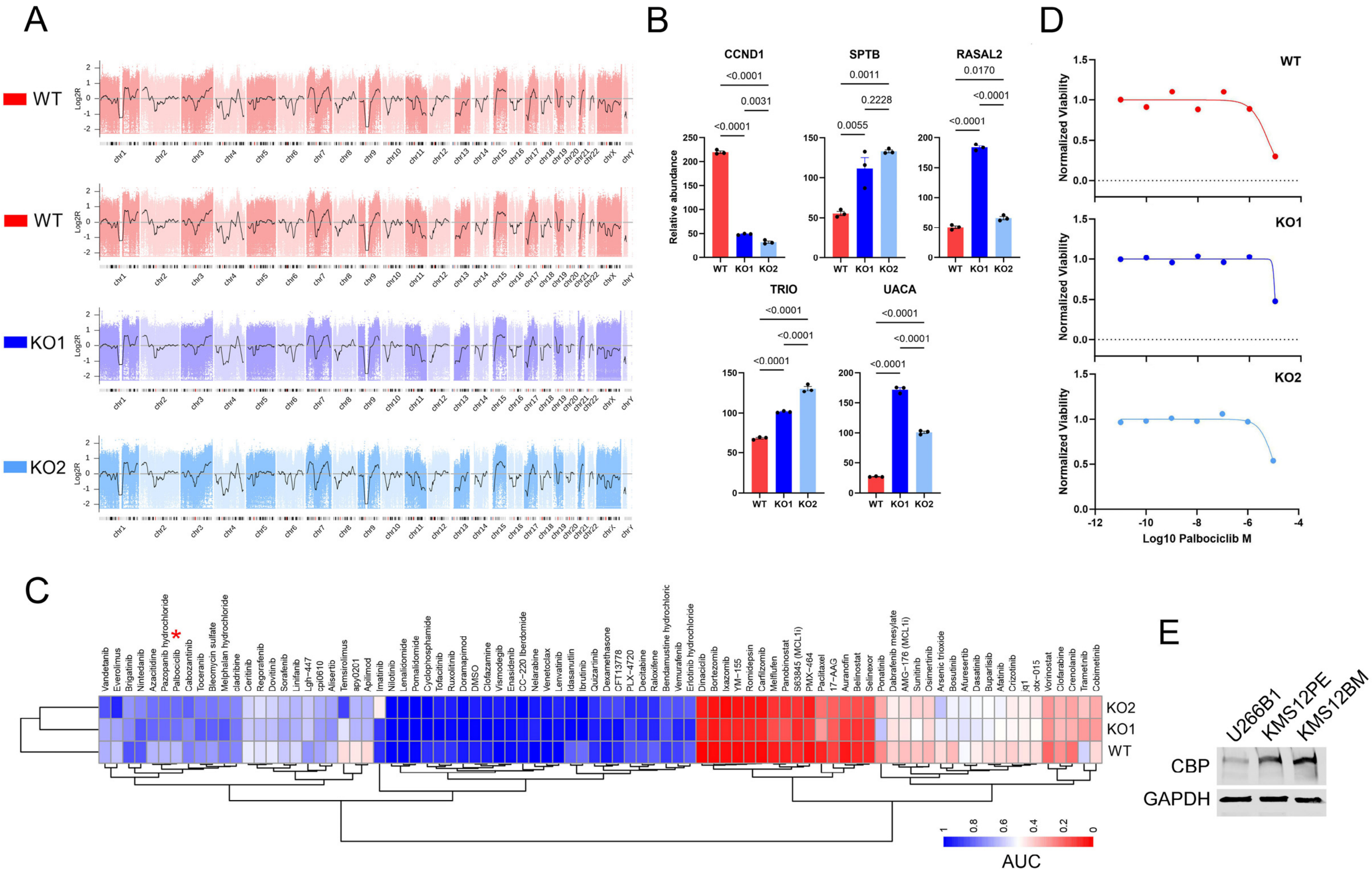


**Supplementary Figure 1: Cyclin D1 promotes cell proliferation and survival in U266B1 cells. A.** Genome-wide copy-number profiles of U266B1 WT and *CCND1* KO cell lines generated from ChIP-seq input data. Orange and blue points show denoised $\log_2$ copy-ratio ($\log_2 R$) coverage bins, colored by chromosomes. The black line represents a moving-average smoothed estimate of broad copy-number state. **B.** Differences in the abundance of five selected proteins among WT, *CCND1* KO1 and *CCND1* KO2. **C.** Response to therapeutic agents in the U266B1 WT, *CCND1* KO1, and *CCND1* KO2 cells, with palbociclib marked with a red asterisk. AUC, area under the curve. **D.** Response curves of U266B1 WT, *CCND1* KO1, and *CCND1* KO2 cells with palbociclib. **E.** Western blot analysis to detect levels of CBP in U266B1 WT, KMS12PE, and KMS12BM cells. GAPDH levels are shown as internal control.

### Supplementary Figure 2: Cyclin D1 is associated with changes in chromatin accessibility and histone modifications.

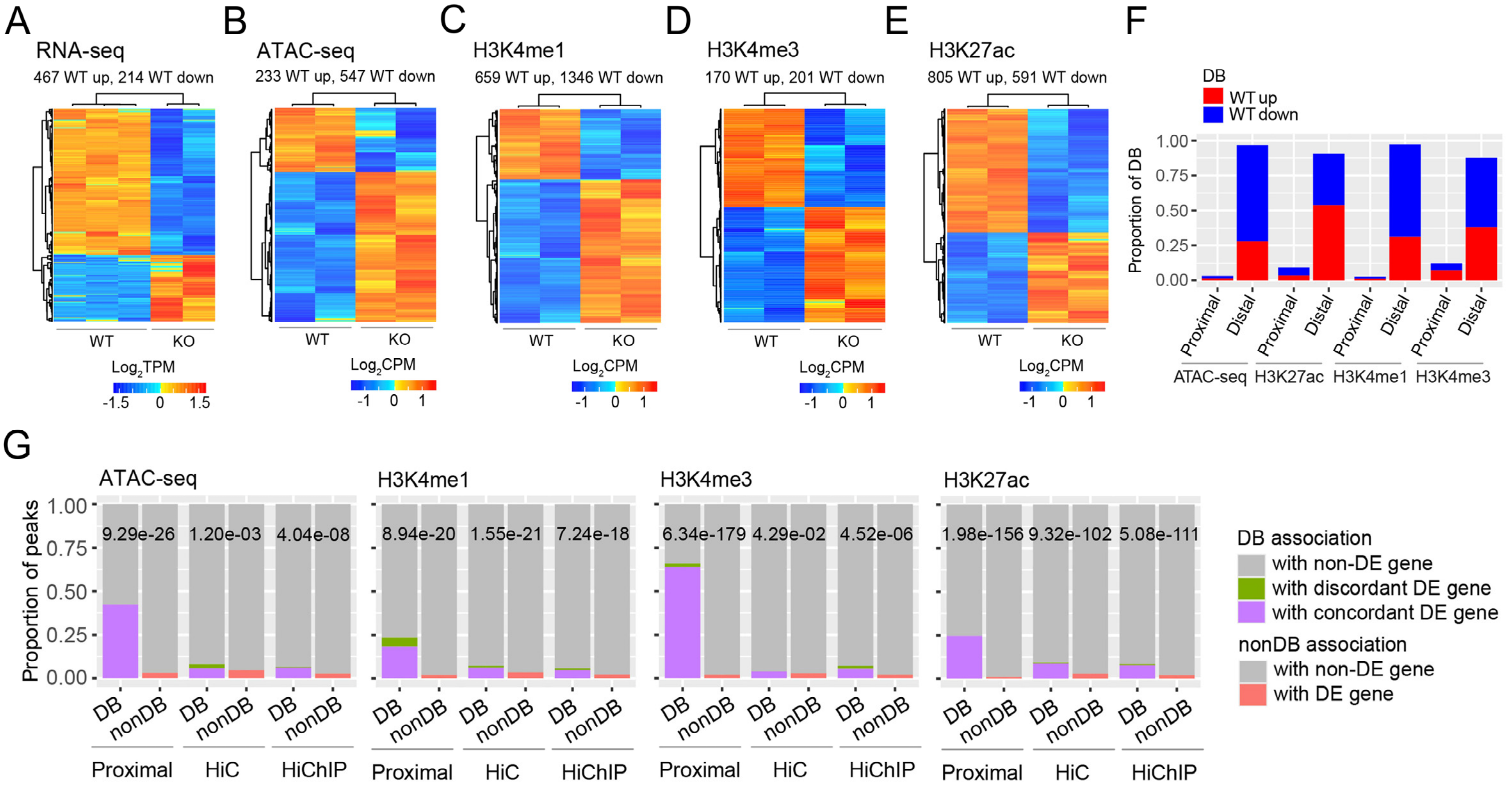


**Supplementary Figure 2: Cyclin D1 is associated with changes in chromatin accessibility and histone modifications. A–E.** Heatmaps illustrate the changes of gene expression (**A**), chromatin accessibility (**B**), and three histone marks (**C**–**E**) upon *CCND1* knockout in U266B1. For RNA-seq, differentially expressed protein-coding genes were identified at the cutoff of FDR $< 0.05$ and absolute fold-change $\geq 2$. For chromatin marks, the cutoff of FDR $< 0.05$ and absolute fold-change $\geq 1.5$ was used. Only differential genes and peaks from chr1–chr22 and chrX that showed changes in replicates were included. WT, wild type; KO, cyclin D1 knockout; CPM, counts-per-million; TPM, transcripts-per-million. **F.** Distribution of differential peaks (“DB”) in proximal (proximal peaks, within TSS ± 2 kb) vs. distal regions (distal peaks, > 2 kb away from TSS) of expressed genes. **G.** Association between differential peaks with differential expression of predicted target genes. Peaks were split into two subsets: differential peaks that showed significant changes in signal between WT and CCND1 KO cells in U266B1 ("DB") and non-differential peaks that showed no significant changes ("nonDB"). Distal peaks were assigned to the nearest expressed genes based on publicly available GM12878 Hi-

C or H3K27ac HiChIP data. Differential peaks were further split into three subsets based on the expression changes of associated genes: associated with DE genes showing concordant changes of expression, with DE genes showing discordant changes of expression, or with non-DE genes. Non-differential peaks were split into two subsets: either linked to DE genes or to non-DE genes. Values in the plot are chi-square test p values. DE, differential expression.

### Supplementary Figure 3: Molecular subtype characterization and additional analyses of *ASS1* regulation and *CD98* expression.

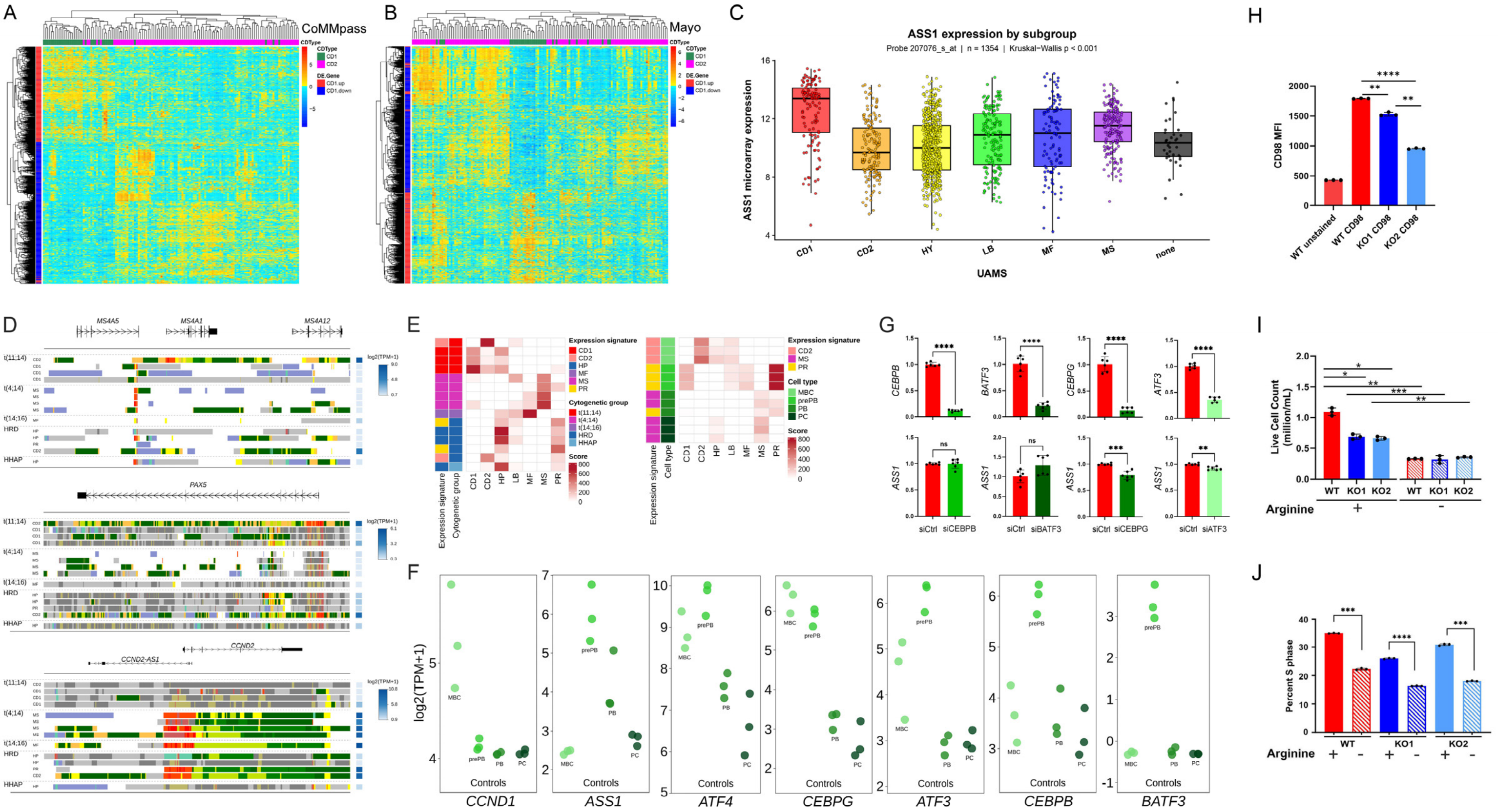



**Supplementary Figure 3: Molecular subtype characterization and additional analyses of *ASS1* regulation and *CD98* expression.** **A**–**B**. Heatmaps showing differentially expressed genes between CD1 and CD2 in CoMMpass in **A** and Mayo Clinic cohort in **B**. Only those shared between the two cohorts with concordant changes of expression were included. **C.** Boxplots showing ASS1 gene expression across molecular subgroups in pretreatment CD138-selected plasma-cell samples from patients with newly diagnosed multiple myeloma (NDMM; $n = 1,354$). Expression was measured using Affymetrix probe set 207076_s_at. Molecular classifications included CD1, CD2, hyperdiploid (HY), low-bone-disease (LB), MAF/MAFB-associated (MF), MMSET-associated (MS), and unclassified samples (none). Boxes represent the interquartile range, horizontal lines indicate medians, and whiskers extend to 1.5 times the interquartile range. Individual points represent samples. *ASS1* expression differed significantly across the molecular classifications (Kruskal–Wallis $P < 0.001$). **D.** Chromatin-state profiles from MM PDX samples at the *MS4A1* (encoding CD20)*, PAX5 and CCND2*

*loci* across cytogenetic subgroups and gene expression signatures [32]. The annotation on the right shows expression of the corresponding gene as $\log_2(\text{TPM} + 1)$, with blue shading indicating expression level. HRD, hyperdiploid; HHAP, hyperhaploid. **E.** Heatmaps showing molecular subtype scores for PDX samples (left) and healthy controls (right). Row annotations specify the assigned expression signature and cytogenetic group for PDX samples or cell type for healthy controls. **F.** Expression levels of selected genes across healthy differentiation controls, including memory B cells (MBC), pre-plasmablasts (prePB), plasmablasts (PB), and plasma cells (PC). **G.** qPCR showing the expression of *CEBPB*, *BATF3*, *CEBPG*, *ATF3*, and *ASS1* following transfection with control siRNA (siCtrl) or siRNA targeting the listed TFs in U266B1 cells. **H.** Flow cytometry evaluating *CD98* median fluorescence intensity (MFI) in U266B1 WT, KO1 and KO2 cells, with unstained WT cells shown as a control. **I.** Differences in cell counts between U266B1 WT and KO in relation with arginine availability. Cells were seeded at 0.3 million/mL and grown in media with or without arginine. No citrulline was added. Cells were counted at the end of the experiment. Each point represents the mean of three technical replicates; error bars indicate standard deviation. **J.** S-phase fraction in U266B1 WT and KO cells grown in regular media (arginine +) or in arginine depleted media (arginine -). No citrulline was added. EdU Flow in cells grown in regular or arginine depleted media was performed on day 4, seeded at 0.3 million/mL. Each point represents the mean of three technical replicates; error bars indicate standard deviation. Statistical significance is based on two-sided paired Student’s t-test, shown as ****$p < 0.0001$, ***$p < 0.001$, **$p < 0.01$, *$p < 0.05$, or non-significant (ns, $p \geq 0.05$).

**Supplementary Figure 4. Epigenetic profiles of the *CCND1* and *ASS1* loci in healthy cells and various hematological and solid tumor samples.**

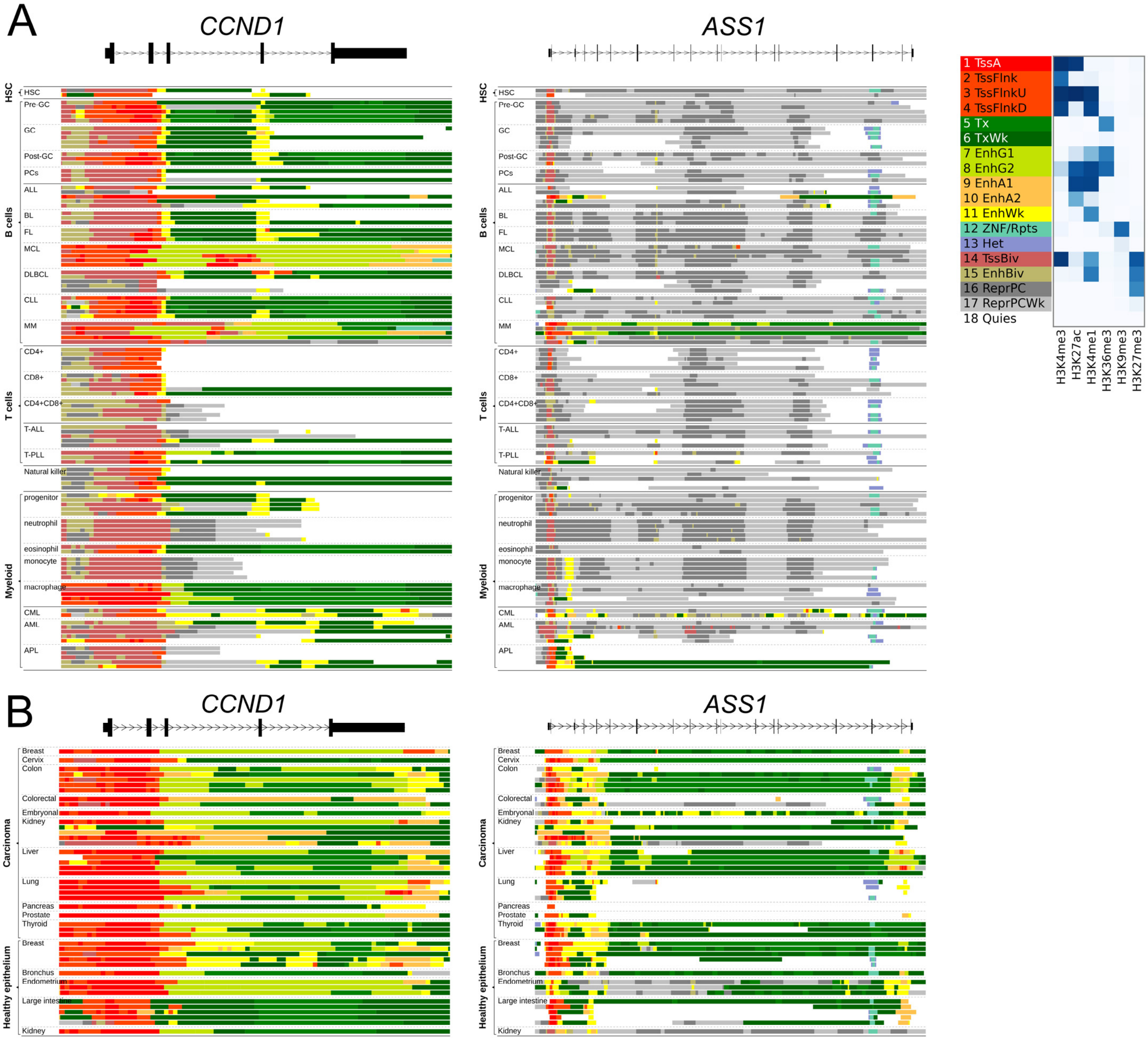


**Supplementary Figure 4. Epigenetic profiles of the *CCND1* and *ASS1* loci in healthy cells and various hematological and solid tumor samples. A.** Chromatin-state profiles from selected EpiATLAS samples at the *CCND1* and *ASS1* loci in hematopoietic cells and hematologic malignancies. **B.** Chromatin-state profiles from selected EpiATLAS samples at the *CCND1* and *ASS1* loci in healthy epithelial tissues and carcinomas. ChromHMM chromatin states and their associated histone-mark profiles are shown in the key. HSC, hematopoietic stem cell; GC, germinal center; pre-GC, pre-germinal center; post-GC, post-germinal center; PC, plasma cell; ALL, acute lymphoblastic leukemia; BL, Burkitt lymphoma; FL, follicular lymphoma; MCL, mantle cell lymphoma; DLBCL, diffuse large B-cell lymphoma; CLL, chronic lymphocytic leukemia; T-ALL, T-cell acute lymphoblastic leukemia; T-PLL, T-cell prolymphocytic leukemia; CML, chronic myeloid leukemia; AML, acute myeloid leukemia; APL, acute promyelocytic leukemia.

### Supplementary Figure 5: Cyclin D1 levels associate with abundances of 17 metabolites and total protein.

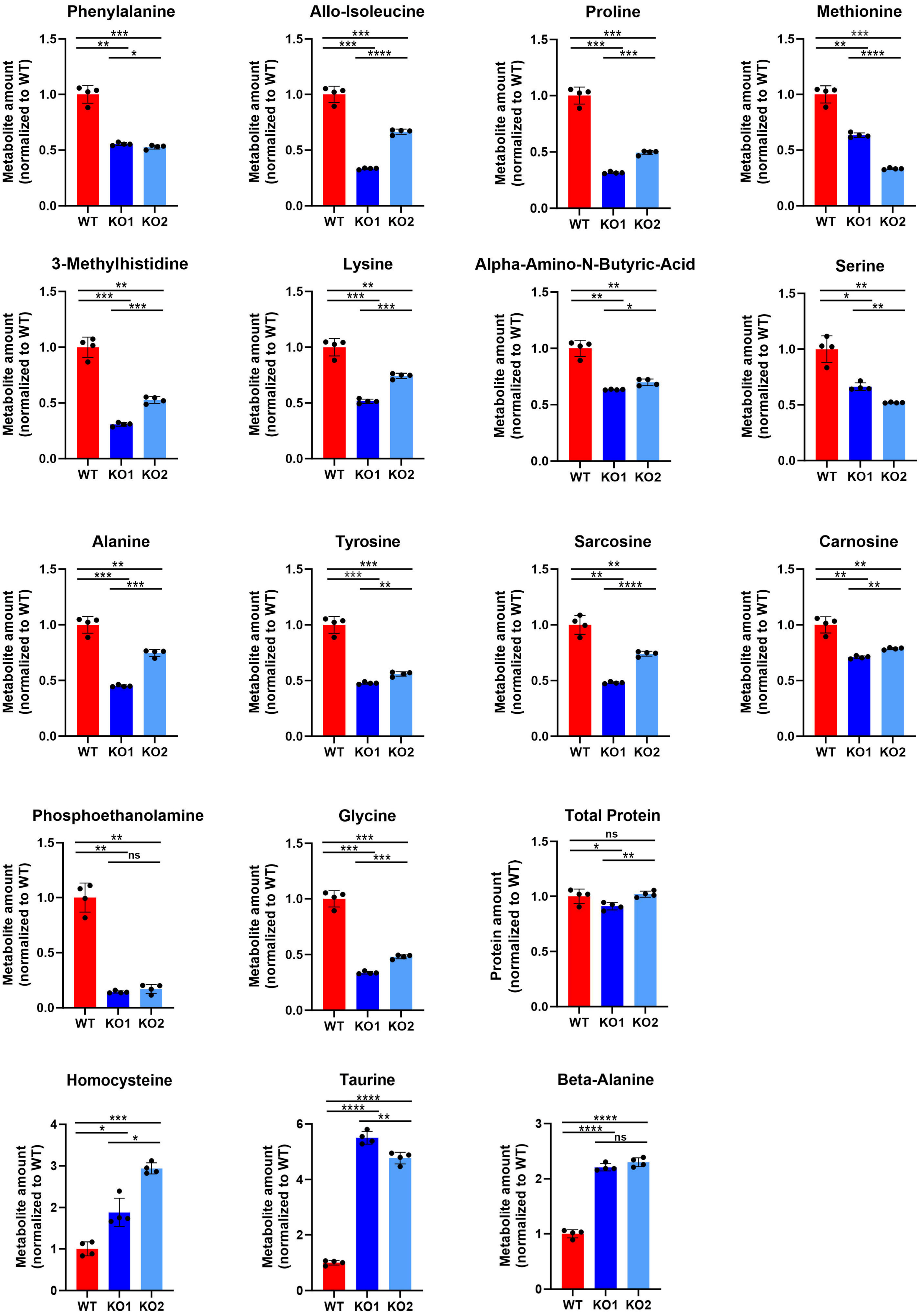

**Supplementary Figure 5: Cyclin D1 levels associate with abundances of 17 metabolites and total protein.** *CCND1* KO led to significant decrease in abundance for 14 metabolites and increase in abundance for the other three metabolites relative to WT. Statistical significance was based on Student’s t-test, shown as $*p < 0.05$, $**p < 0.01$, $***p < 0.001$, $****p < 0.0001$; ns, not significant ($p \geq 0.05$).
